# Mitochondrial gene rearrangements in Strepsiptera and phylogeny of the family Stylopidae

**DOI:** 10.64898/2026.12.07.772083

**Authors:** Carlos Leyton Rotella, Meri Lähteenaro, Daniel Benda, Jakub Straka, Johannes Bergsten

## Abstract

Due to its unique features, the mitochondrial genome has been widely used to investigate evolutionary relationships. While mtDNA gene arrangements are generally conserved in arthropods, particular groups such as some parasitic taxa, can exhibit high variability in gene order. Previous research has shown that Strepsiptera, an insect order characterised by a parasitic lifestyle, displays some mtDNA rearrangements. We obtained newly assembled mitogenomes from seven of the nine different Stylopidae genera (*Crawfordia, Eurystylops, Halictoxenos, Hylecthrus, Kinzelbachus, Melittostylops*, and *Stylops*) and demonstrate that each genus has a distinct gene order. Four clades with synapomorphic gene rearrangements are inferred within Strepsiptera: one rearrangement shared across all analysed Strepsiptera, two shared by Stylopidae, Xenidae, and Halictophagidae, one shared between *Stylops* and *Eurystylops*, and three rearrangements shared by all *Stylops*. The genus *Stylops* exhibits the most highly rearranged mitochondrial genome within Strepsiptera, including rearrangements of several protein-coding genes, patterns not documented previously in the order. Furthermore, newly assembled mitochondrial genomes from 44 different *Stylops* species reveal that all share the same highly rearranged gene order. Phylogenetic analyses, using all 37 mitochondrial genes, provide the most comprehensive molecular phylogenetic hypothesis on Stylopidae to date and further support for previous intrageneric phylogenetic conclusions on *Stylops* based on nuclear data.

## Introduction

The mitochondrial (mt) genome in animals has been extensively studied for its utility in exploring evolutionary relationships due to its unique characteristics, such as its high copy number in cells, high mutation rate compared to nuclear DNA (nDNA), minimal recombination, and relatively small size, which makes it easier to sequence and analyse (Merheb et al., 2019). Typically, the animal mitochondrial genome contains a coding region comprising 37 genes: 13 protein-coding genes (PCGs), 22 transfer RNAs (tRNAs), two ribosomal RNAs (rRNAs), and a long non-coding region known as the A+T-rich region or Control Region (Cameron, 2014). The mtDNA genes can be used either as individual genetic markers, using their nucleotide sequences, or through comparisons of gene order rearrangements among related lineages, a method referred to as the examination of “mitochondrial genome morphology” (Dowton et al., 2002).

Depending on the taxa, mitogenome gene order and content can be highly variable, especially in groups such as Mollusca, Bryozoa, Tunicata, and Acari (Struck et al., 2023). In contrast, some large groups such as arthropods and chordates (particularly vertebrates) exhibit highly conserved gene order (Bernt et al., 2013; Boore, 1999; Cameron, 2014). In these cases, mt genome gene rearrangements are considered rare genomic changes (Rokas & Holland, 2000) with very low rates of homoplasy due to the vast number of possible combinations (Cameron, 2014). Therefore, distinct gene orders resulting from gene rearrangements can provide valuable phylogenetic information (Curole & Kocher, 1999). For instance, it has been shown that the ancestral mitochondrial gene order of arthropods differs from that of the common ancestor of insects and crustaceans by a single tRNA transposition. This minimal difference provided early evidence supporting the monophyly of Crustacea and Hexapoda in Pancrustacea (Boore et al., 1995, 1998).

Mitochondrial rearrangements can be classified into three different types. Transpositions (also referred to as translocations in previous studies) involve one or more genes that move to a new position but remain in the same DNA strand (Cameron, 2014). Inversions are defined as a gene or group of genes that switch from one strand to the other (e.g. from the majority J-strand to the minority N-strand), remaining in the same position within the mitogenome but changing transcriptional polarity. Lastly, inverse transpositions are a combination of the two, where a gene or a group of genes is both relocated and switches strand in relation to its original position (Cameron, 2014).

In addition to identifying the types of rearrangements, it is crucial to understand their most plausible underlying mechanisms. Among the mechanisms proposed to explain gene rearrangements, the most commonly invoked is the tandem duplication-random loss (TDRL) model, which is usually used to explain transpositions. In the TDRL model, a portion of the genome duplicates, resulting in two copies of the same genes in tandem (Moritz et al., 1987; Boore, 2000). Due to this redundancy, mutations accumulate in either copy of the gene, leading to a loss of function. Subsequently, selective pressure for reduction of the genome size eliminates the non-functional copy, potentially resulting in a new gene order (fig. 1 a; Rand, 1994; Cameron, 2014).

**Figure 1.**
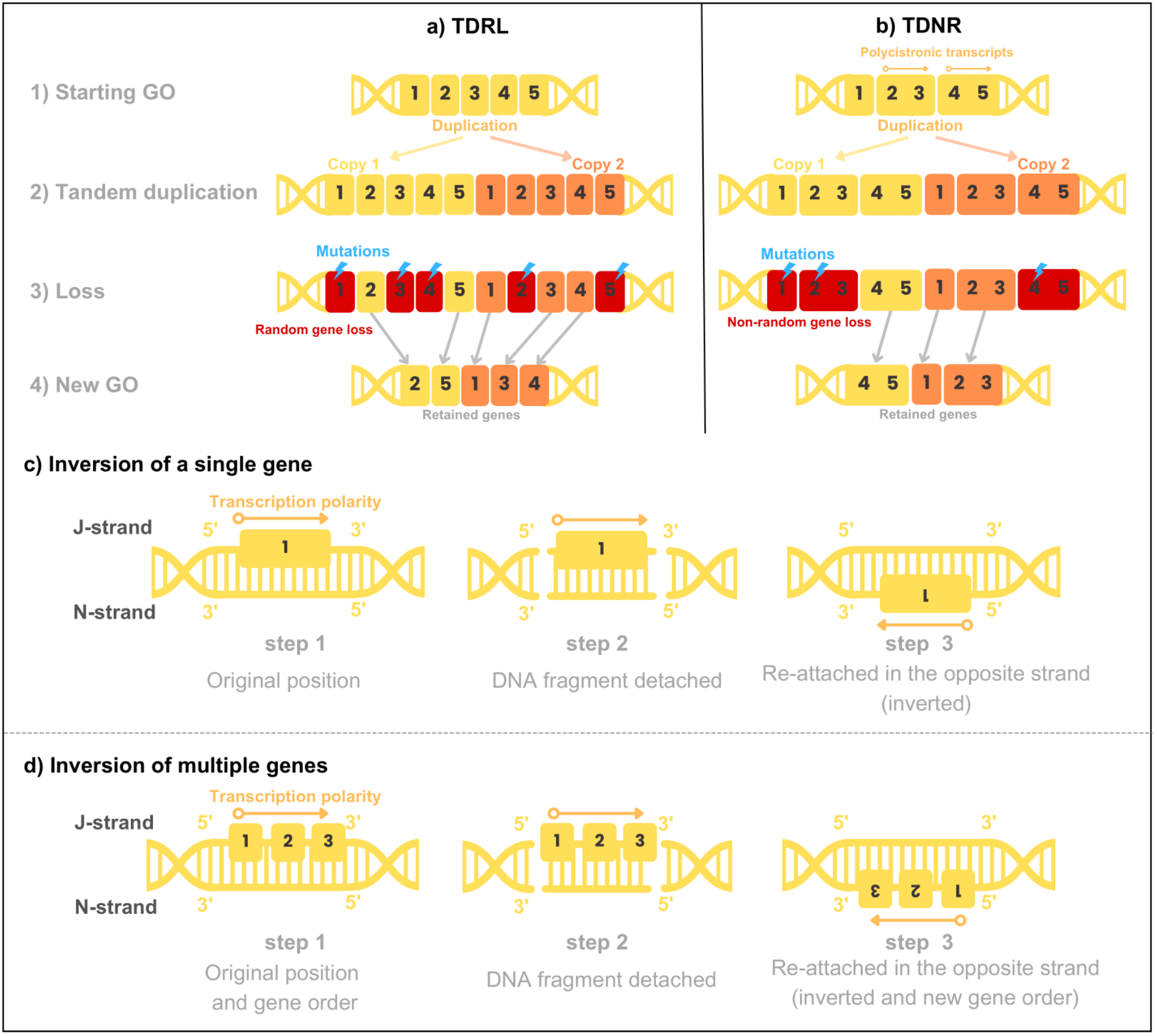
Schematic representation of a) Tandem Duplication–Random Loss (TDRL), b) Tandem Duplication–Non-Random Loss (TDNR) illustrating gene transpositions, and inversion of c) single and d) multiple genes. Genes are shown as numbers; genes from the “copy 1” are shown in yellow rectangles; genes from the “copy 2” in orange rectangles; mutations affecting gene function are indicated as blue lightning bolts; gene deletions (due to loss of function) as red rectangles; resulting retained genes forming a new gene order indicated by grey arrows. a) In the TDRL model, genes are lost independently, resulting in a new gene order. b) In the TDNR model, polycistronic transcription leads to the co-deletion of genes when one gene loses function within a transcript, producing a new gene order constrained by linked genes. c) An inversion of a single gene remains in the same position, inverting transcription polarity. d) An inversion of multiple genes remains in the same relative position, but the set of inverted genes inverts both transcription polarity and gene order.

Another gene rearrangement mechanism is tandem duplication followed by non-random deletion (TDNR), which, like TDRL, can also explain transpositions. However, in TDNR, the loss of gene copies is constrained by polycistronic transcripts, referred to as “transcriptional blocks” by Cameron (2014). A polycistronic transcript is an mRNA that contains two or more consecutive genes. For example, ATP8–ATP6 and ND4–ND4L are gene pairs that are expressed in polycistronic transcripts in the heteropteran *Erthesina fullo* (Gao et al., 2016). For a gene to retain its function, it must be expressed. If the transcription promoter loses its function, the entire mRNA would fail to be transcribed, leading to the elimination of the unexpressed consecutive gene copies (fig. 1 b; Lavrov et al., 2002). In this case, the conserved gene order throughout evolutionary history is not random, but influenced by gene expression, so that genes co-expressed in the same transcript tend to retain their relative positions.

It has been suggested for duplication-loss models (TDRL and TDNR) that genes adjacent to the origin of replication are more likely to be involved in rearrangements, as duplications occur during replication (Moritz et al., 1987; Cameron, 2014), either by erroneous initiation and termination (Macey et al., 1997) or through strand slippage and mispairing (Madsen et al., 1993).

Recombination is the proposed mechanism to explain inversions. Although there has been a long-standing debate over whether animal mitochondrial genomes undergo recombination, several studies have provided evidence suggesting its occurrence in various animal species (Ladoukakis & Zouros, 2001; Hoarau et al., 2002; D’Aurelio et al., 2004; Sato et al., 2005; Guo et al., 2006; Ujvari et al., 2007; Fan et al., 2012; Ma & O’Farrell, 2015; Strakova et al., 2016; Klucnika et al., 2022). Despite ongoing debate, gene inversion can only be explained by a recombination event, in which a small fragment detaches and is subsequently re-attached in the opposite orientation (Dowton & Campbell, 2001; Kong et al., 2009) (see fig. 1.c-d for a graphical representation of an inversion, although the mechanism of recombination in mitochondria remains unknown).

While mechanisms such as duplication-loss models and recombination can explain how mitochondrial genes rearrange, the frequency and likelihood of these events may be influenced by additional biological factors. One such factor frequently proposed in the literature is parasitism (Cameron, 2014). This theory derives from the number of gene rearrangements observed in parasitic species (Dowton & Austin, 1999; Shao et al., 2001). However, the hypothesis has been tested for Diptera and Hymenoptera, concluding that for these taxa there is no strong association between increased rates of rearrangements and the evolution of parasitism (Castro et al., 2002; Dowton et al., 2009). Nevertheless, these early studies had a limited taxon sampling and incomplete, variable mitogenome representations. Despite previous conclusions regarding Hymenoptera and Diptera, other studies have found a significant correlation between increased rearrangement rates and mitochondrial nucleotide substitution rates (Shao, 2003). At the same time, there is a significant correlation between increased nucleotide substitution rates and a parasitic lifestyle accounting for their locomotory capacity (Jakovlić et al., 2023). Since parasites with limited or no locomotion require less energy and can rely on host-derived metabolic resources, this would result in a relaxation of purifying selection on mt genes, a pattern supported by recent findings (Jakovlić et al., 2023). Thus, applying the principle of transitivity suggests a potential correlation between mitochondrial gene rearrangements and a parasitic lifestyle, which remains to be demonstrated.

One insect order that exhibits both a parasitic lifestyle and mitochondrial gene rearrangements is Strepsiptera Kirby (Carapelli et al., 2006; McMahon et al., 2009; Niehuis et al., 2012; Zhang et al., 2021; Dong et al., 2022; Towett-Kirui et al., 2022). This insect order is characterised by their extreme sexual dimorphism. Males develop into short-lived, free-living adults, while adult females retain paedomorphic features and resemble the endoparasitic larval stage (Weingardt et al., 2023). In the suborder Mengenillidia with less than 20 known species, the life cycle involves both males and females emerging from the host to pupate and hatch as free-living adults. In contrast, in the suborder Stylopidia with remaining diversity of about 580 species, females remain entirely endoparasitic throughout life (fig. 2; orange cycle), while males remain parasitising the host at the pupal stage but emerge later as briefly free-living adults (fig. 2; yellow cycle). In Stylopidia, as the female is host-bound for life, mating occurs while the pheromone-emitting female protrudes from the host’s abdomen, and the male injects sperm through a paragenital structure in the female’s cephalothorax (fig. 2; intersection of cycles; Kinzelbach, 1971; Kathirithamby, 1989, 2009, 2025).

**Figure 2.**
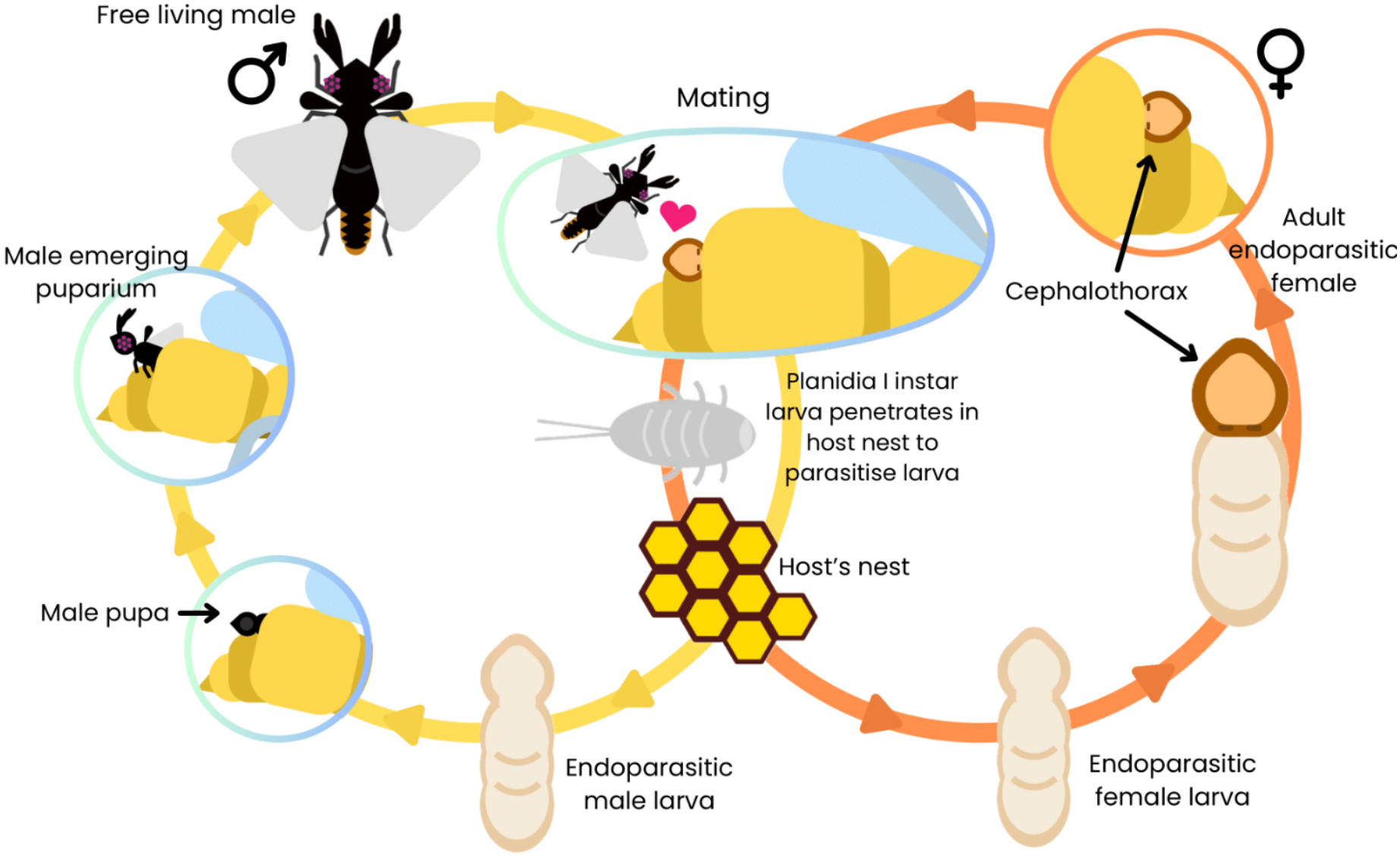
Life cycle of Stylopidia. Male life cycle (yellow), female life cycle (orange). Based on Kathirithamby et al. (2015)

Beyond their unique morphology and life cycles, Strepsiptera are also notable for their mitochondrial gene order, which consistently exhibits gene rearrangements, despite the limited number of available mitogenomes. Early reports of these rearrangements were merely isolated observations (Carapelli et al., 2006; McMahon et al., 2009; Dong et al., 2022), primarily due to the scarcity of Strepsiptera mitochondrial genomes. As more mitochondrial genomes became available, some authors made comparative observations. For example, in *Mengenilla moldrzyki* Pohl et al., the gene order was found to be identical to that of *Mengenilla australensis* Kifune & Hirashima, except for the absence of trnV in the incomplete *M. australensis* sequence (Niehuis et al., 2012). Zhang et al. (2021) noted gene rearrangements in *Xenos yangi* Dong, Liu & Li, *Xenos vesparum* Rossius, and *M. australensis* involving tRNAs in three main regions: between the genes NAD3 and NAD5, between NAD5 and NAD4, and between rrnS and NAD2 (see asterisks in fig. 3a). More recently, the most comprehensive effort to identify shared and unique gene rearrangements in Strepsiptera was conducted by Towett-Kirui et al. (2022), studying *Dipterophagus daci* Drew & Allwood. They compared its mitochondrial gene order to that of *X. yangi*, *X. vesparum*, *M. moldrzyki*, and *M. australensis*, identifying six rearrangements, three shared with other Strepsiptera and three unique to *D. daci* (fig. 3a). Lastly, when the mitogenome of *Stylops ater* Reichert was assembled, the gene order was described as highly rearranged, including rearrangements of multiple PCGs (Bergsten et al. in review; fig. 3b).

**Figure 3.**
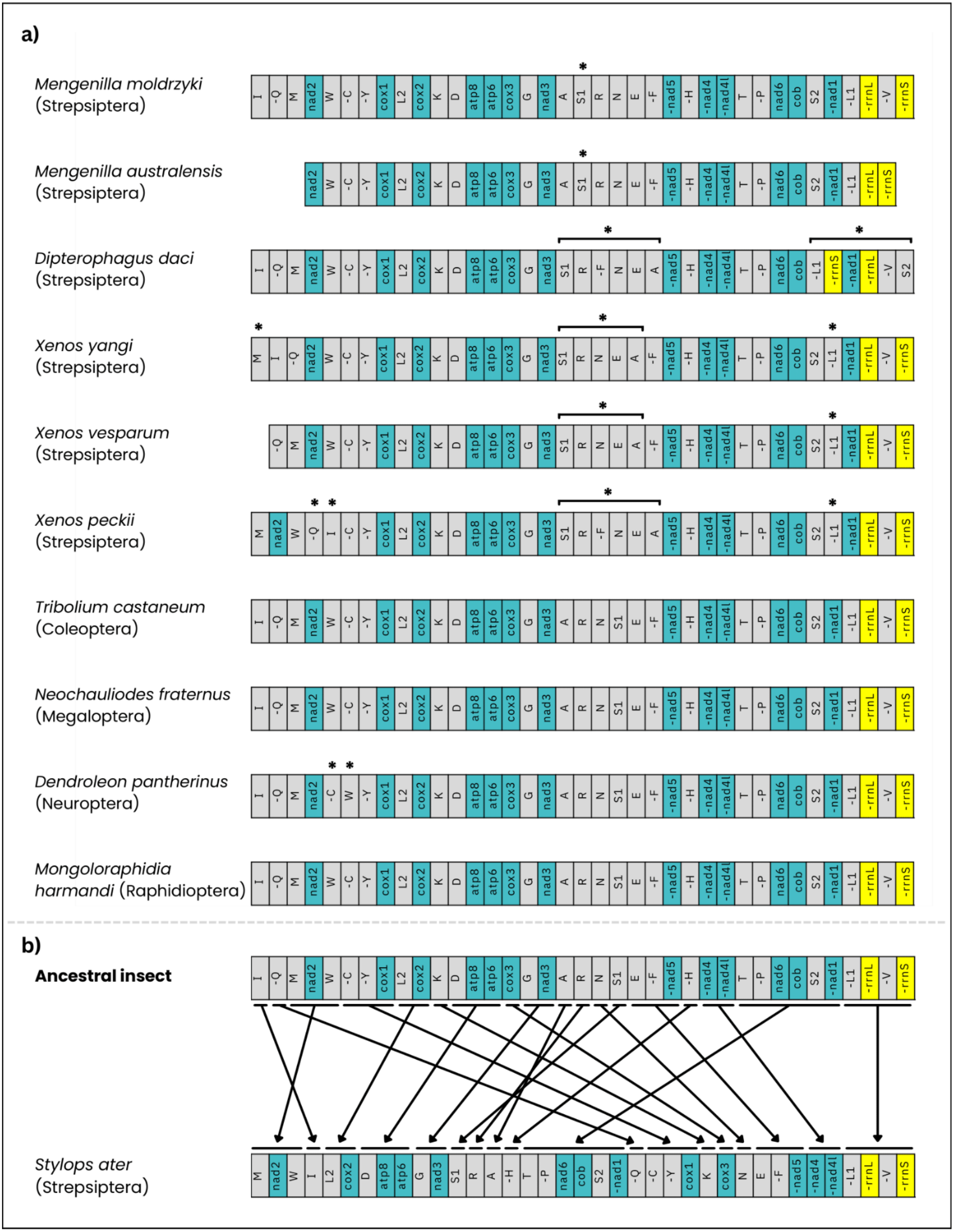
Mitogenome gene order of seven available Strepsiptera species, *Tribolium castaneum* (Coleoptera), *Neochauliodes fraternus* (Megaloptera), *Dendroleon pantherinus* (Neuroptera), *Mongoloraphidia harmandi* (Raphidioptera), and the ancestral insect, based on Towett-Kirui et al. (2022). a) Asterisks mark rearranged genes or regions in relation to the ancestral insect gene order. b) Gene order of *Stylops ater*, illustrating the highly rearranged mitogenome relative to the ancestral insect; arrows indicate the corresponding positions of genes in the ancestral mitogenome.

Considering that a parasitic lifestyle may be associated with an increased rate of mitochondrial gene rearrangements, and given the gene rearrangements reported to date in all Strepsiptera species with available mitochondrial genomes, we expect that other members of Strepsiptera also exhibit such rearrangements. Moreover, given the precedent of *Stylops ater*, we consider members of the suborder Stylopidia, particularly the family Stylopidae Kirby, as highly interesting candidates for the examination of mitogenome gene morphology.

The main objective of this study is to assemble and annotate whole mitochondrial genomes for a broad representation of the diverse genus *Stylops* Kirby and the family Stylopidae. These genomes will be used to compare gene orders within and among genera of Stylopidae, as well as with other members of Strepsiptera with available mitochondrial genomes and with the ancestral insect mitochondrial genome. Additionally, we will reconstruct any shared rearrangements between species that might be phylogenetically informative for the phylogeny of *Stylops*, Stylopidae, and Strepsiptera. Finally, we aim to conduct phylogenetic analyses with the new mitogenomic data and compare the results with the current phylogenetic understanding of *Stylops* and Stylopidae based on nuclear DNA.

## Material and methods

### Data acquisition

We used available shotgun genomic data from Lähteenaro et al. (2024) of 49 specimens of ∼44 species of *Stylops*, and from Straka & Benda (in prep.) of one representative species from six additional genera within the family Stylopidae (*Crawfordia* Pierce, *Melittostylops* Kinzelbach, *Hylecthrus* Saunders, *Halictoxenos* Pierce, *Kinzelbachus* Özdikmen, and *Eurystylops* Bohart), as well as from two additional representatives of the family Xenidae (*Paraxenos* Saunders and *Brasixenos* Kogan & Oliveira). The datasets consisted of raw Illumina paired-end sequencing reads.

### Assembly and annotation

We used FastQC (Andrews, 2010) and MultiQC (Ewels et al., 2016) to check and visualise a summarised report of raw read quality and adapter content, both before and after adapter trimming. Adapter removal was performed using Trimmomatic v0.39 (Bolger et al., 2014), with no quality filtering or low-quality trimming applied as recommended for a subsequent assembly using NOVOPlasty (Dierckxsens et al., 2016). All mitogenomes were assembled using NOVOPlasty for *de novo* assembly. The genome range was fixed in a range between 14,000–30,000 bp, and the k-mer size was set to 33 but adjusted between 21–45 if NOVOPlasty failed to assemble all 37 mitochondrial genes into a single contig. As “seeds,” we used the COI or NAD2 sequences from the same species when available, otherwise, we used the seed sequence of the closest relative based on the *Stylops* phylogeny presented in Lähteenaro et al. (2024). In all cases, the seed served only to “fish out” the homologous sequence from the target genome, ensuring that each mitochondrial genome was assembled exclusively from the sample’s own reads by setting the “extend seed directly” option to “no”. The paired-end (PE) Illumina sequencing data used for the assembly had reads of 151 bp, and the insert size was set to 300 bp. The assembly process was configured to reduce ambiguous bases (N’s), without using heteroplasmy configuration.

We used GetOrganelle as an alternative de novo assembler to further assess the gene order for each genus obtained with NOVOPlasty. For *Stylops*, given the availability of multiple species, we specifically selected *Stylops ater*, as this species was of particular interest for sequence comparison to both the NOVOPlasty assembly and the previously available HiFi long-read assembly (Bergsten et al. in review). The COI gene was used as seed, with a k-mer size of 33 bp. Additionally, sequence reads were mapped to the assemblies using Bowtie2 (Langmead & Salzberg, 2012) to evaluate per-site read coverage, and the summarized results were visualized in a Circos plot (Krzywinski et al., 2009).

All published mitogenomes were downloaded from GenBank (*Xenos peckii*, CM079275; *Xenos vesparum*, DQ364229; *Xenos yangi*, MW222190 and NC067052; *Dipterophagus daci*, NC058598; *Mengenilla australiensis*, GU188852; *Mengenilla moldrzyki*, NC018545; *Stylops ater*, Bergsten et al. in review) (Table S1) and annotated under the same protocol as the newly assembled genomes. The initial annotation of mitochondrial genomes was conducted using MITOS2 (Al Arab et al., 2017; Donath et al., 2019) on Galaxy (The Galaxy Community et al., 2024), selecting the invertebrate mitochondrial genetic code, and the remaining parameters set as default. Further confirmation was made using MITOS (Bernt et al., 2013), tRNAscan-SE (Lowe & Chan, 2016), and ARWEN (Laslett & Canbäck, 2008), to check any discrepancies in annotation, such as different gene orders, and absence of expected genes.

As MITOS2 and MITOS varied in their prediction of ATP8, we confirmed ATP8 using DeepTMHMM 1.0 (Hallgren et al., 2022) and Ali2D (Zimmermann et al., 2018; Gabler et al., 2020) for predicting transmembrane helices within the protein sequences, followed by comparison with ATP8 sequences from other available Strepsiptera species. Furthermore, we used HHblits (Remmert et al., 2012; Zimmermann et al., 2018; Gabler et al., 2020), a sequence search tool like BLAST but able to find more distant homologs using hidden Markov models (HMM) to identify the protein through searches against the UniRef30_2023_02 database.

The nucleotide composition (A+T) of the mitochondrial genomes was calculated using Seqtk (O’Halloran, 2017) on Galaxy for comparisons between *Stylops* species and across other Strepsiptera taxa. For each PCG, start and stop codons were identified by examining translated alignments in AliView (Larsson, 2014).

### Phylogenetic inference

Each non-protein-coding mitochondrial gene (tRNA and rRNA) was aligned independently using L-ins-i implemented in MAFFT (Katoh & Standley, 2013). Each protein-coding gene (PCG) was aligned independently with Muscle 3.8.31 (Edgar, 2004) and using translated amino acids as implemented in AliView (Larsson, 2014).

MrBayes 3.2.7a (Ronquist et al., 2012) was used to test whether a strict clock was rejected in favour of a relaxed clock model (Ronquist et al., 2020). Phylogenetic analyses were conducted with Maximum Likelihood inference using IQtree (Nguyen et al., 2015) and Bayesian inference using BEAST2 (Bouckaert et al., 2014). We followed a 16-analyses sensitivity strategy (Table 1) to evaluate if the exclusion of certain characters (such as the third codon position of PCGs and tRNA genes) or taxa had an effect on topology or nodal support. Trees from Bayesian clock analyses were rooted using the simultaneously sampled root position. Trees from Maximum Likelihood analyses were rooted between Mengenillidae and Stylopidia following undisputed phylogenetic evidence (Pohl & Beutel, 2005; McMahon et al., 2011; Kathirithamby, 2025).

**Table 1.**
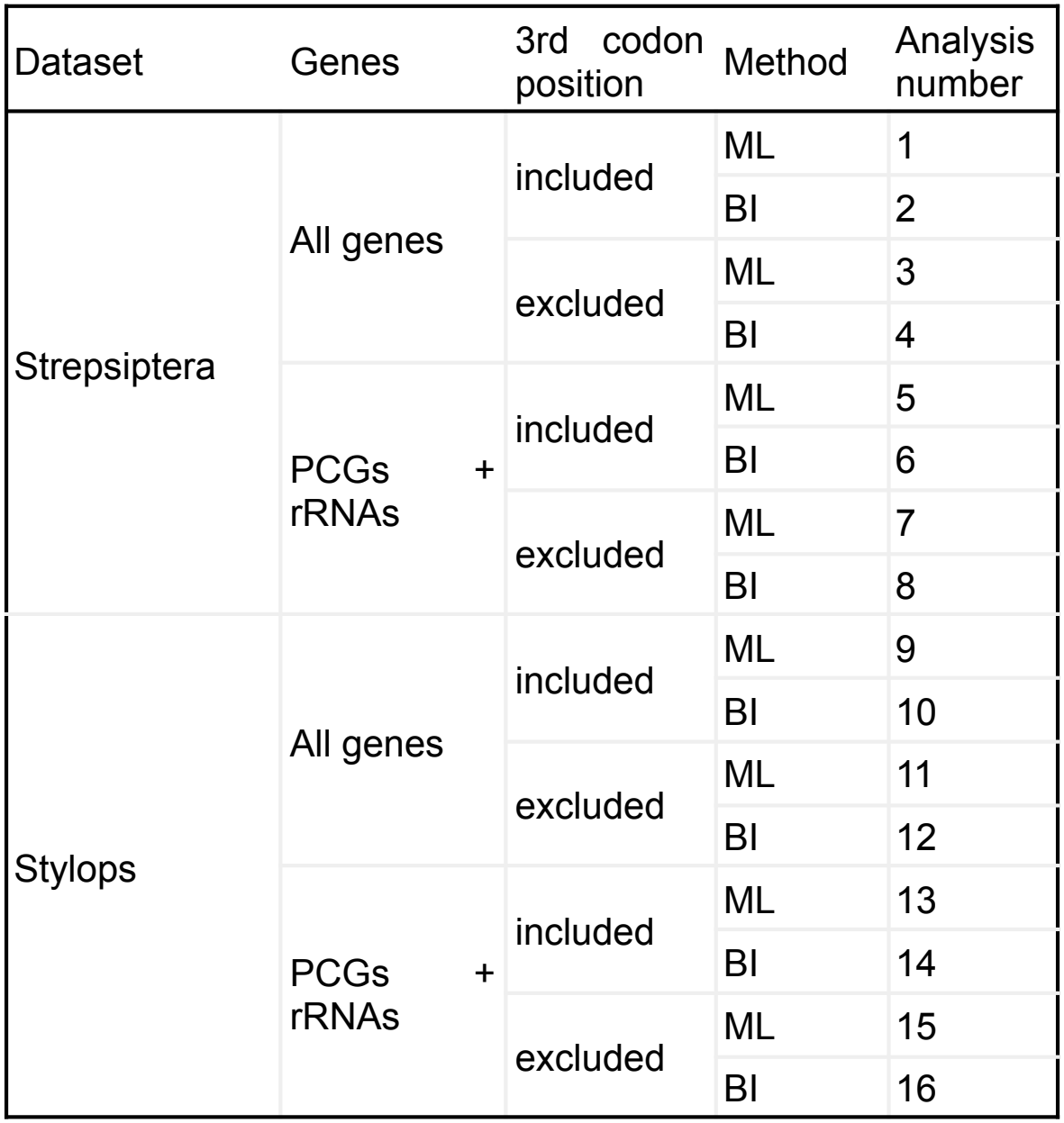
Summary of the variations for each of the 16 phylogenetic analyses performed on the complete (Strepsiptera) and reduced (*Stylops*) datasets using mitochondrial genomes. Analyses vary by gene set (either all mitochondrial genes or only protein-coding genes plus rRNAs), inclusion or exclusion of third codon positions, and the optimality criterion applied for phylogenetic inference (Maximum Likelihood, ML; Bayesian Inference, BI). Each combination is assigned a unique analysis number for reference throughout this study.

| Dataset | Genes | 3rd codon position | Method | Analysis number |
|---|---|---|---|---|
| Strepsiptera | All genes | included | ML | 1 |
|  |  |  | BI | 2 |
|  |  | excluded | ML | 3 |
|  |  |  | BI | 4 |
|  | PCGs + rRNAs | included | ML | 5 |
|  |  |  | BI | 6 |
|  |  | excluded | ML | 7 |
|  |  |  | BI | 8 |
| Stylops | All genes | included | ML | 9 |
|  |  |  | BI | 10 |
|  |  | excluded | ML | 11 |
|  |  |  | BI | 12 |
|  | PCGs + rRNAs | included | ML | 13 |
|  |  |  | BI | 14 |
|  |  | excluded | ML | 15 |
|  |  |  | BI | 16 |

All Maximum Likelihood analyses were run using IQtree. Datasets were partitioned based on gene definitions, and the best-fit substitution model for each partition was selected using ModelFinder (Kalyaanamoorthy et al., 2017), based on the Bayesian Information Criterion (BIC; Schwarz, 1978), with FreeRate heterogeneity incorporated into the model selection process. For branch support, we used UltraFast Bootstrap (10,000 replicates), max iterations of 1,000, minimum correlation coefficient of 0.99, and SH-aLRT branch test with 1,000 replicates. For IQ-tree search parameters, we selected a perturbation strength of 0.5 and a stopping rule set to 100.

Bayesian analyses were conducted using BEAST2. Genes were separated into different partitions with unlinked substitution and clock models, but linked trees and branch lengths. Substitution models were selected using bModelTest (Bouckaert & Drummond, 2017) with the option “all reversible” models, selecting empirical frequencies and estimating the mutation rate. A Fast Relaxed Log-Normal Clock was selected, with a mean clock rate of (1.0), Tree prior set to Yule Model, and MCMC chain length set to 100,000,000 sampled every 10,000 generations. Convergence of MCMC runs were evaluated using Tracer 1.7.2 (Rambaut et al., 2018), and parameter values with effective sample size (ESS) >200 were considered sufficiently sampled. A maximum clade credibility tree was built after discarding 10% of sampled trees as burn-in using TreeAnnotator 2.7.7 as part of the BEAST2 package.

The full dataset comprised all 37 mitochondrial genes, except for species with incomplete mitogenomes, such as the assembly for *Kinzelbachus friesei*, which only included genes initially assembled by NOVOPlasty lacking eight genes (see Results). A later assembly with GetOrganelle recovered three additional genes, reducing the number of missing genes to five. However, we did not re-run the phylogenetic analyses including these additional genes, as their effect on tree topology is expected to be negligible given the overall stability of phylogenetic results and the size of the character matrix. Furthermore, two genomes available on GenBank were also incomplete: *Mengenilla australensis* lacked tRNAs I, Q, M, and V, while *Xenos vesparum* lacked tRNA I.

Additionally, reduced datasets were generated by selectively excluding certain characters, genes, or taxa. The excluded characters were the 3rd codon positions of PCGs to account for their possible saturation. Their inclusion has been reported to either result in serious artefacts (Cameron et al., 2012) or to be the source of the majority of existing phylogenetic signal in a dataset (Nelson et al., 2012). However, removing these sites may be the only method to detect potential issues (Cameron, 2014). Thus, we follow the recommended standard practice, assessing its effect on the topology and node support by including and excluding these sites in replicated analyses (Cameron, 2014). In addition, to evaluate the saturation in third codon positions, we used Xia’s test (Xia et al., 2003) with DAMBE7 (Xia, 2018) and saturation plots: uncorrected p-distance vs tree distance following Klopfstein et al. (2013), and uncorrected p-distance vs substitution model p-distance as in Lähteenaro et al. (2024).

Another excluded category in certain datasets was the tRNA genes, since they are sometimes thought to be poor phylogenetic markers for the reason that they are short sequences (∼70 bp) and include invariant regions (Widmann et al., 2010). Nevertheless, we found no prior studies that explicitly tested and rejected the use of all 22 tRNA genes collectively. Therefore, we explored their impact on tree topology and node support.

Lastly, we explored if the phylogenetic relationships within *Stylops* were affected by outgroup sampling. All analyses were therefore repeated for a second dataset restricted to *Stylops* spp. In the Bayesian analyses of this restricted dataset, outgroups were completely excluded since BEAST2 samples the root from the posterior probabilities. In maximum likelihood analyses an outgroup was necessary for rooting purposes, thus, *Eurystylops oenipontana* was included as the genus was recovered as sister to *Stylops* by Lähteenaro et al. (2024). Combinations of included/excluded characters for each dataset (named Strepsiptera and *Stylops*) together with the two optimality criteria (ML or BI) resulted in the abovementioned 16-analyses sensitivity strategy (Table 1).

To summarise the partly conflicting phylogenetic resolutions within *Stylops* from the sixteen analyses we used a Cluster Network Consensus implemented in Dendroscope v3.8.10 (Huson & Scornavacca, 2012). The network was constructed by retaining all clusters that occurred in at least 20% of the input trees. Clusters that are mutually compatible form the tree-like backbone of the network and are represented by regular tree branches (shown in black in fig. S1). Clusters that are incompatible between the phylogenetic analyses, but that meet the frequency threshold, are incorporated through reticulate branches, showing alternative topological relationships (shown in blue in fig. S1). Node support was not used in the construction of the Cluster Network but added a posteriori onto the corresponding nodes using a color-coded scheme to facilitate the visualisation of the overall support for each clade across all phylogenetic analyses.

### Gene rearrangement analysis

To reconstruct ancestral gene rearrangements in the evolutionary history of Strepsiptera, we used TreeREx (Bernt et al., 2008), which is an extended version of the CREx algorithm (Bernt et al., 2007). CREx is an algorithm for heuristic searches of gene rearrangements among two gene orders. It identifies gene rearrangement operations (such as transpositions, inversions, inverse transpositions, and TDRLs) needed to convert one gene order into another. Since the number of possible rearrangement scenarios is extremely large, exact reconstruction is not feasible. Instead, CREx uses a heuristic method to estimate the most likely and parsimonious scenario based on patterns in the gene order data (Bernt & Middendorf, 2011).

While CREx can only infer rearrangements between pairs of gene orders, TreeREx extends the pairwise comparison approach to multiple gene orders by integrating a phylogenetic framework. TreeREx requires a predefined phylogenetic tree to map the rearrangement operations inferred by CREx onto the tree’s internal and terminal branches, and to infer putative gene orders at the ancestral nodes. This enables the reconstruction of ancestral states and the rearrangement events that led to the observed gene orders in extant taxa (Bernt et al., 2008; Babbucci et al., 2014).

CREx infers rearrangement “operations”, but these operations do not directly correspond to rearrangement types as defined in the introduction. While transposition, inversion, and inverse transposition rearrangement operations correspond directly to rearrangement types, a TDRL operation is inferred when multiple transpositions to different positions can be explained as a single rearrangement event. Although TDRL is a mechanism underlying gene rearrangements rather than a rearrangement itself, we refer to it as a rearrangement in the Results and Discussion sections for congruence with the output provided by TreeREx.

TreeREx infers ancestral gene orders in the phylogenetic tree from the leaves toward the root, analysing small subtrees consisting of three or four taxa at a time. For each such subtree, the algorithm compares gene orders between pairs of taxa and identifies shared rearrangement operations (such as transpositions, inversions, inverse transpositions, and TDRL) that are likely to have occurred in their common ancestors.

Consider the three-taxon subtree ((A, B), C), where A and B share a most recent common ancestor, M. To infer the gene rearrangements along the branch from M to A, the algorithm first determines the set of rearrangements required to transform B into A and, separately, those required to transform C into A. The intersection of these two sets (i.e., the rearrangement operations common to both transformations) is then inferred to represent the evolutionary changes along the branch from M to A (Babbucci et al., 2014).

To test whether the ancestral gene order at node M is reliable, the inferred rearrangement events are reversed from species A and B back toward M. If both paths with their reversed rearrangement events reconstruct the same gene order at node M, it is considered consistent and the putative gene order is assigned to that node. When this consistency cannot be achieved, TreeREx applies a fallback strategy. This involves generating several possible ancestral gene orders for each side of the subtree, based on different combinations of the identified rearrangement events. All combinations of these candidate gene orders are then evaluated, and the pair that requires the smallest total number of changes is selected (Bernt et al., 2008; Babbucci et al., 2014).

Since TreeREx cannot assess gene deletions, we only used species with complete mitogenomes (all 37 genes), excluding *Xenos vesparum*, *Mengenilla australensis*, and *Kinzelbachus friesei*. For *Eurystylops oenipontana*, trnI was included as it was recovered by NOVOPlasty, and this species shows a conserved gene order compared to the ancestral insect. However, the position of trnI is not fully supported by GetOrganelle or by coverage plots. Given that the overall gene order is highly conserved across analyses, we consider that the likelihood that this uncertainty affects the TreeREx results to be low.

Additionally, due to extensive gene rearrangements in *Stylops*, *Melittostylops*, and *Crawfordia*, which introduced inconsistencies in the TreeREx analysis, we excluded tRNAs from the dataset in a second analysis. This decision was based on the fact that tRNAs rearrange more frequently than PCGs and ribosomal genes (Jia et al., 2018; D. Kong et al., 2025), a rate difference not accounted for by TreeREx. By excluding the tRNAs, we explore the possibility of identifying potential synapomorphies that may have been obscured by the extensive tRNA rearrangements in Strepsiptera.

TreeREx was run for both datasets using three methods in the following order: strong consistency (-s), weak consistency (-w), and parsimonious weak consistency (-W), as recommended by Bernt et al. (2008).

To further refine the results, we manually re-evaluated overly complex or biologically implausible rearrangement scenarios, particularly at nodes recovered as inconsistent by TreeREx. Our goal was to explore if more realistic alternatives existed based on known biases not accounted for by TreeREx. For this purpose, we applied the following criteria: i) minimising reversals to ancestral gene orders, ii) reducing rearrangements of PCGs and rRNAS, iii) reducing the number of inversions by favouring other rearrangements, and iv) reducing synapomorphies that require complex rearrangement scenarios to be explained.

## Results

### Assembly and annotation

A total of 56 Strepsiptera mitogenomes were assembled: 49 *Stylops* (of 37 different identified species and 7 unidentified species), six additional mitogenomes belonging to other genera of the Stylopidae family (*Crawfordia labiata*, *Kinzelbachus friezei*, *Hylecthrus rubi*, *Halictoxenos tumulorum*, *Mellitostylops hesperapium* and *Eurystylops oenipontana*), and two mitogenomes of Xenidae (*Paraxenos erberi* and *Brasixenos* sp.). According to NOVOPlasty, 26 mitogenomes were circularised, while for the remaining 30, the software did not produce complete circular mitogenomes.

Gene annotation revealed that all 37 mitochondrial genes were identified in 55 of the 56 assemblies. For *Kinzelbachus friesei,* eight genes (Cox3, rrnS, rrnL, trnS1, trnR, trnD, trnL1, and trnV) were not present in the NOVOPlasty assembled contig.

The assemblies obtained with GetOrganelle generally confirmed those generated with NOVOPlasty, with two exceptions. For *Eurystylops oenipontana*, GetOrganelle did not recover trnI, whereas for *Kinzelbachus friesei* it recovered three genes absent from the NOVOPlasty assembly (cox3, trnS1, and trnR). In most cases, the A+T-rich region assembled by GetOrganelle was shorter than that obtained with NOVOPlasty. However, all downstream analyses were conducted with the NOVOPlasty assemblies, as this tool was used consistently across taxa. GetOrganelle was applied only to one representative per genus, primarily to confirm gene order.

Initially, MITOS2 failed to annotate ATP8 in 44 assemblies of *Stylops*, whereas MITOS identified ATP8 in all assemblies that were successfully annotated. All ATP8 sequences were identified by inspecting the first 20 bp downstream of the start codon of ATP6, as these genes typically overlap. A ∼300 bp sequence, including the initial 20 bp of ATP6, was extracted and aligned against all annotated ATP8 sequences. The sequences were then trimmed based on the identified start and stop codons. Furthermore, both DeepTMHMM 1.0 and Ali2D consistently predicted a single α-helix/transmembrane domain across all ATP8 sequences. Finally, HHblits searches confirmed the identity of the translated ATP8 sequences for all *Stylops* analysed. The top 25 hitlist yielded high-probability hits (≥ 96.17%) to ATP8 homologs across multiple arthropod taxa. The top match was the ATP8 of the copepod *Lovenula raynerae* (98.01% probability, E-value = 8.6e-8), with consistent support from different taxa, including the Strepsiptera *Xenos vesparum* (97.35 % probability, E-value = 8.6e-6) further validating the gene annotation.

The average size of the mitogenome assemblies by NOVOPlasty was 18,311 bp (standard deviation = 3,896 bp). The largest assembly was that of *S. cornii* (30,032 bp), and the shortest assembly was for *Kinzelbachus friesei* (13,604 bp). The average total length of the concatenated gene set (excluding *Kinzelbachus friesei*) was 14,340 bp (standard deviation = 78.98 bp), which is notably smaller than the average assembly size. The remaining sequence length in each assembly primarily corresponds to the A+T-rich region.

The nucleotide A+T composition of the assembled Strepsiptera mitogenomes was on average 84.06%. The highest A+T composition was observed in *Stylops obsoletus* (Id: SDi1) at 88.64%, while the lowest occurred in *Brasixenos* sp. (Id: XPo13) with 76.90%. Across the 37 mitochondrial genes, the average A+T content was 82.47%. The specimen with the highest A+T content in the gene set was *S.* sp. aff. *liliputanus* ex *verticalis* (Id: SAc1) at 84.66%, and again, *Brasixenos* sp. (ID: XPo13) showed the lowest, with 77.64% (A+T content for each specimen is listed in Table S2). The seven mitogenome sequences available from GenBank showed an average A+T content of 82.84%. The highest A+T composition was observed in *Xenos peckii* (85.45%), while the lowest was found in *Xenos vesparum* (79.32%). When considering only the gene regions, the average A+T content was slightly lower at 82.07%, with *X. peckii* still exhibiting the highest (84.98%) and *X. vesparum* the lowest (78.98%). The A+T composition of the available Strepsiptera mitogenomes falls within the range observed in the mitogenomes assembled in this study (Table S2).

Overall, the assembled mitogenomes show high coverage. Read coverage for the coding region is relatively homogenous in some taxa (e.g., *Crawfordia*, *Halictoxenos*, *Hylecthrus*, and *Paraxenos*), whereas in others it displays more pronounced peaks (e.g., *Eurystylops*, *Kinzelbachus*, *Melittostylops*, *Stylops*, and *Brasixenos*; fig. S2-S10). In *Eurystylops*, coverage is consistently high except for a short non-coding sequence between trnI and trnQ, which exhibits extremely low coverage (fig. S3). Similarly, in *Kinzelbachus*, a part of the long non-coding region supposedly “A+T-rich region” near the 3′ end of NAD1 shows markedly reduced coverage, showing a discontinuity in the read coverage (fig. S6). Another notable pattern is the presence of extremely high coverage within portions of the A+T-rich region in several taxa (*Crawfordia*, *Halictoxenos*, *Melittostylops*, *Stylops*, *Paraxenos*, and *Brasixenos*) compared with the average coverage of coding regions (figs. S2, S4, S7-S10).

**Figure 4.**
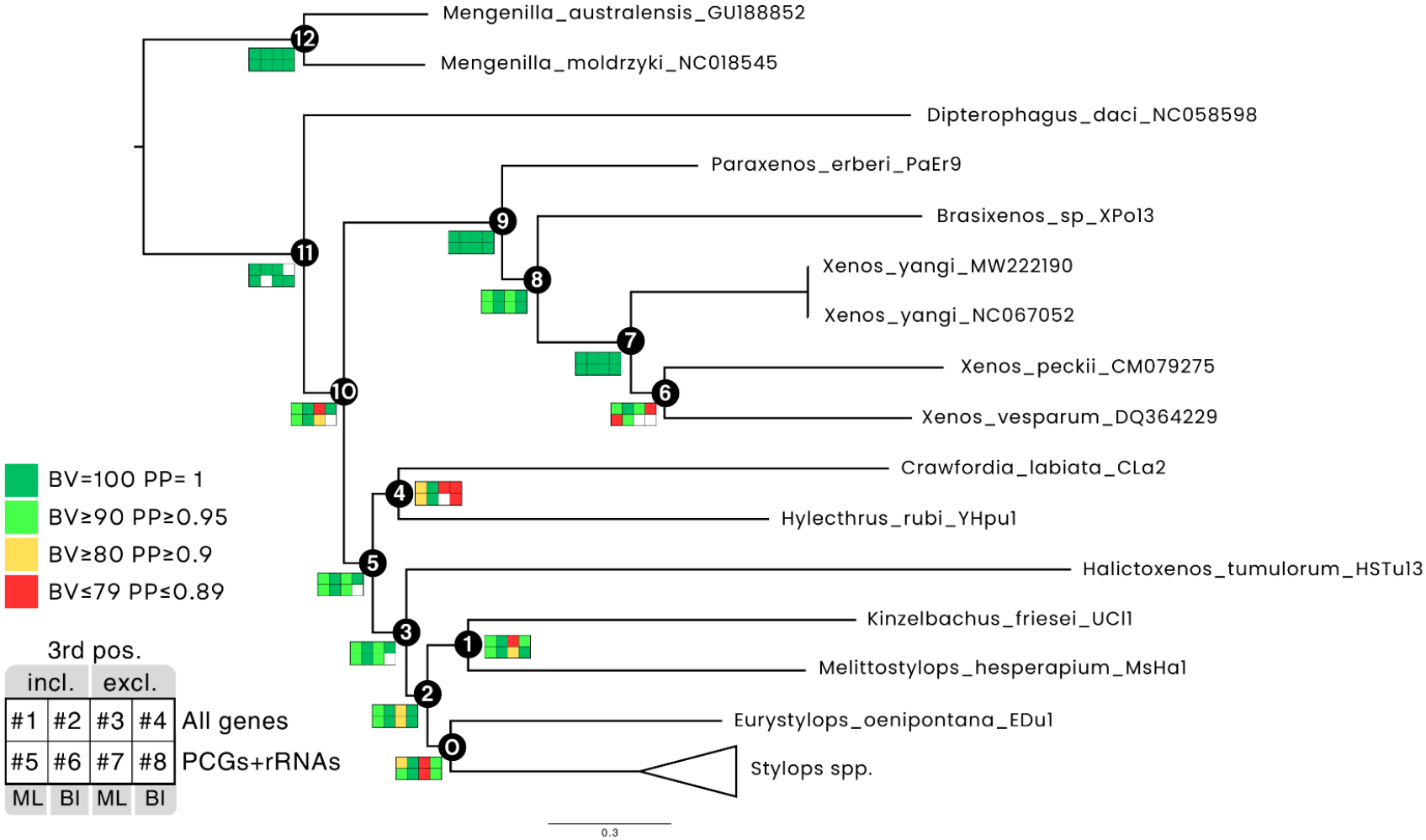
Phylogenetic tree of Strepsiptera reconstructed using mitochondrial genomes. Tree from analysis 1. Numbers on nodes correspond to labels used to refer to nodes in the text. Each grid by a node contains support values from each analysis. Square colours represent node support: for ML, ultrafast bootstrap values (BV); for BI, posterior probabilities (PP). White squares indicate an alternative topology not shown in the figure. Analyses 1–4 used all 37 mitochondrial genes, while analyses 5–8 included only 15 genes (13 protein-coding and 2 ribosomal RNA genes). Third codon positions of PCGs were either included (incl.) or excluded (excl.) as indicated. Maximum likelihood (ML) analyses correspond to the odd-numbered analyses, and Bayesian inference (BI) analyses correspond to the even-numbered analyses. Node 9 corresponds to the family Xenidae, and Node 5 to the family Stylopidae, together monophyletic in node 10.

### Gene order

From the assembled mitogenomes and annotations, gene orders were obtained (fig. S11). All assembled *Stylops* species exhibited the exact same gene order. However, each genus of Stylopidae displayed a distinct gene order as a consequence of gene rearrangements (fig. S11), ranging from single inversions or transpositions of individual tRNAs to more extensive modifications involving a combination of rearrangements of multiple tRNAs and PCGs. These rearrangements are examined in detail in the TreeREx analysis below since the gene rearrangement analysis first requires a phylogeny.

### Phylogeny of Stylopidae

Monophyly of Stylopidae was confirmed in all analyses (BV ≥ 94, PPs = 1; fig. 4, node 5) except in analysis 8 clearly suffered from an artefact (see discussion). Among genera of the Stylopidae family, our analyses (Analyses 1–8) recovered three distinct topologies. Analyses 1–6 produced fully congruent topologies (as in fig. 4). *Stylops* + *Eurystylops* formed a clade (node 0) in all analyses, mostly highly supported (BV ≥ 88, PPs ≥ 0.97), except in Analyses 3 and 7 (ML, third codon positions excluded; BV ≤ 67). Similarly, *Kinzelbachus* + *Melittostylops* (node 1) formed a well-supported clade (BV ≥ 81, PPs ≥ 0.98), with reduced support only in Analysis 3 (BV = 59). These two clades (*Stylops* spp. + *Eurystylops* and *Kinzelbachus* + *Melittostylops*; node 2) were together monophyletic with strong support across all analyses (BV ≥ 88, PPs = 1).

*Halictoxenos* was resolved as sister to the clade of *Stylops* + *Eurystylops* + *Kinzelbachus* + *Melittostylops* (node 3), also strongly supported in all analyses (BV ≥ 92, PPs = 1) except in analysis 8 (BI, tRNAs and 3rd codon positions excluded), which recovered a paraphyletic Stylopidae with long-branched *Dipterophagus* (Halictophagidae) and *Halictoxenos* sisters (PPs = 1). *Crawfordia* and *Hylecthrus* (node 4) were recovered as sister genera in all analyses (BV ≥ 71, PPs ≥ 0.8) except in analysis 7, which weakly (BV = 52) recovered all Stylopidae genera except *Hylecthrus* as a clade.

Notably, analyses 1–2 and 5–6 exhibited stable topologies with consistently high nodal support. While analyses with third codon positions excluded (analyses 3–4) yielded the same stable topology for Stylopidae, they showed reduced support for nodes 0–2, 4, 6, and 10. In contrast, when combining the exclusion of third codon position with the exclusion of tRNAs (analyses 7-8), phylogenetic results yielded for each optimality criterion (ML and BI) an alternative topology.

*Stylops* was maximally supported as monophyletic in all analyses where monophyly was tested (Analyses 1–8). Evolutionary relationships within *Stylops* were assessed across all analyses (1–16), which produced ten distinct topologies. All species groups as defined by Lähteenaro et al. (2024), as well as the main clades I and II, were recovered as monophyletic except for *cressoni* where the placement of *S. elongatus* remained unresolved between the *cressoni* and *childreni* species groups. Relationships among the 12 species groups were resolved, except for the position of the *nubeculae* and *ater* species groups, which remain uncertain (fig. S1).

### Gene rearrangement analysis

Based on the results of the mitogenomic phylogenetic analyses of Strepsiptera and the gene order of species in which all 37 genes were identified through annotation, TreeREx inferred 27 rearrangement events along the phylogeny (fig. S12 unaltered TreeREx output). Of these, eight nodes were found to be consistent, while the remaining four nodes were inconsistent (nodes 0, 4, 7, and 11). The inconsistent nodes have in common that they are adjacent to an internode with a combination of transpositions, inversions, or TDRLs. Inconsistent nodes were reevaluated, and those considered implausible according to our four rearrangement criteria were revised accordingly (see Discussion). Following these revisions, after modifications, we retained 23 rearrangements (fig. 5 revised TreeREx output). While all 23 rearrangements are presented in fig. 5, we generally focus on the gene rearrangements identified as synapomorphies for more than one terminal taxon in the results and discussion.

**Figure 5.**
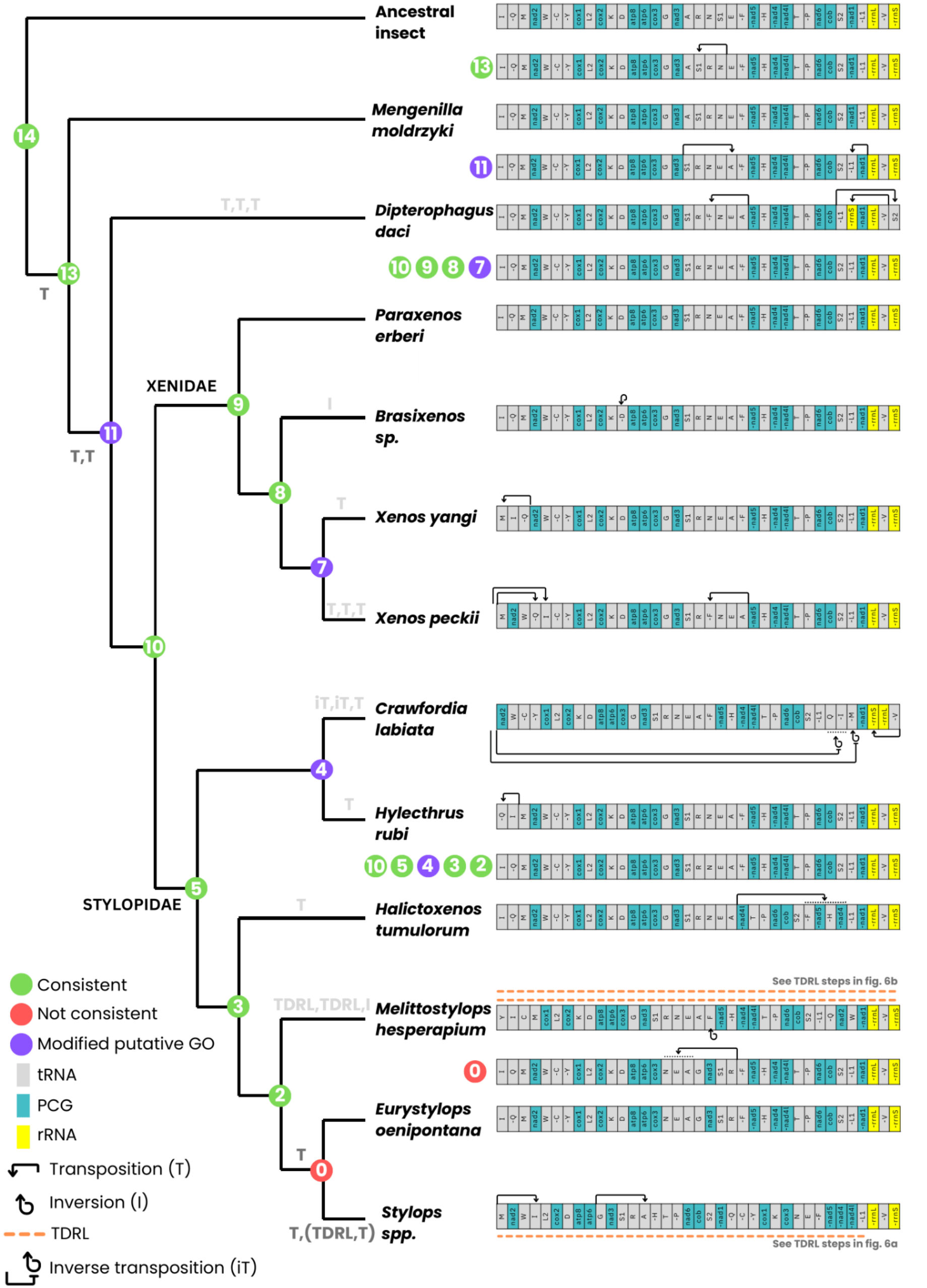
Gene rearrangement reconstruction in the phylogenetic tree of Strepsiptera. Nodes are colour-coded to reflect TreeREx consistency (green: consistent, red: inconsistent, violet: manually modified gene rearrangement events following selected criteria) and numbered for reference as in Figure 4. Gene orders for terminal taxa (by species/genus) and ancestral putative gene orders (by node numbers) are illustrated to the right. Gene orders display protein-coding genes (PCGs; blue), tRNAs (grey), and rRNAs (yellow), with minority strand orientation explicitly marked with minus (-). Rearrangement events: transpositions (T; arrows indicate original (tail) and new (head) positions of relocated genes, multi-gene sets marked by black dotted lines), inversions (I; spiral arrows), inverse transpositions (iT; combination of symbols of transposition and inversion) and Tandem Duplication Random Loss (TDRL; orange dashed lines). Rearrangement abbreviations are mapped onto branches according to recommended TreeREx analysis (in the following order: strong consistency, weak consistency, and parsimonious weak consistency).

### Deeper gene rearrangements in Strepsiptera

The TreeREx analysis identified a single mitochondrial gene rearrangement at the base of Strepsiptera in relation to the ancestral insect gene order. The rearrangement involves the transposition of trnS1 to a position between trnA and trnR (fig. 5). A subsequent rearrangement alters the position of trnA (see below), and as a result, the gene order trnA–trnS1–trnR is only observed in *Mengenilla*. However, the derived gene order trnS1–trnR is conserved across all analysed Strepsiptera species (fig. 5; fig. S11).

At the node that corresponds to Stylopidia (node 11), two rearrangements were inferred (fig. S12): i) a transposition of trnA to between trnE and trnF, and ii) a TDRL event involving nad1–trnL1–rrnL–trnV–rrnS resulting in the new gene order trnL1–rrnS–nad1–rrnL–trnV. Additionally, in the branch from node 11 to *Dipterophagus* a transposition of trnF to between trnR and trnN was inferred, while trnS2 was transposed to a new position at the 5’ end of trnV. From node 11 to node 10 (clade Xenidae + Stylopidae), a single transposition of rrnS was inferred to the 5’ end of trnV, which suggests a reversal to the ancestral state seen in *Mengenilla* and the ancestral insect gene order. However, it is important to note that this reversal occurred between node 11 and node 10, and node 11 was recovered as inconsistent (fig. S12). Considering our first criterion (minimising reversals to ancestral gene orders), we re-evaluated the rearrangement scenario of node 11, and modified the TDRL that implies two independent transpositions of the genes trnL1 and rrnS. The reversal is caused specifically by the transposition of rrnS, which is consistently at the 5’ of the trnV in all Xenidae and Stylopidae, except for *Crawfordia.* Thus, our modification consists of keeping the transposition of the trnL1 from the 5’ to the 3’ end of nad1 at node 11 (fig. 5). This modification requires an additional transposition of rrnS in the branch to *Dipterophagus daci*, but it also eliminates the necessity of the transposition of the rrnS (reversal) at node 10 (compare fig. 5 and S12).

### Gene rearrangements in Stylopidae

In Stylopidae, from node 5 to node 4, a transposition of trnQ to a new position at the 5’ end of trnI was inferred (fig. S12). Subsequently, the putative gene order of node 4 is the same as observed in *Hylecthrus*, indicating no inferred rearrangements in the terminal branch that leads to *Hylecthrus*. In contrast, from node 4 to *Crawfordia*, five rearrangements are inferred in total, three independent inversions: i) inversion of trnQ, ii) inversion of trnM, and iii) the inversion of 36 genes except trnI. Note that an inversion of a large set of genes is equivalent to inverting only the excluded genes. Therefore, the inversion of the 36 genes can also be interpreted as the inversion of trnI. Additionally, two transpositions were inferred: iv) a transposition of rrnS to between nad1 and rrnL, and v) a transposition of the consecutive genes nad1–rrnS–rrnL–trnV to the 5’ end of trnM (fig. S12).

According to our third and fourth criteria, we aim to reduce the number of inversions by favouring other rearrangements, and to minimise inferences of synapomorphies that can only be explained by complex rearrangement scenarios. The synapomorphy of the clade *Crawfordia* + *Hylecthrus*, is the order in the transfer RNAs (Q–I–M), however, this results from a complex sequence of rearrangement, as they represent an inverted transcription polarity. The modification we made consists of eliminating the shared rearrangement event (transposition of trnQ) in node 4, by placing it in the branch to *Hylecthrus* (fig. 5). Furthermore, in the branch to *Crawfordia* two inverse transpositions and a transposition are required to explain the gene order: i) inverse transposition of tnI–trnQ, inverting the gene order to trnQ–trnI and moving to a new position between trnL1 and nad1, ii) an inverse transposition of trnM, moving to a new position between trnI and nad1, and iii) the transposition of rrnS to between nad1 and rrnL (fig. 5).

From node 3 to *Halictoxenos*, a transposition was inferred for nad4l–trnT–trnP–nad6–cob–trnS2 (2013 bp) to between trnA and trnF. This rearrangement can also be interpreted as the transposition of trnF–nad5–trnH–nad4 (2974 bp) to between trnS2 and trnL1. These genes are contiguous in node 3 (trnF–nad5–trnH–nad4–nad4l–trnT–trnP–nad6–cob–trnS2), but their relative positions with respect to each other were switched to the new order nad4l–trnT–trnP–nad6–cob–trnS2–trnF–nad5–trnH–nad4 in *Halictoxenos*. As most transpositions are likely caused by duplication-loss events, we illustrate this unique rearrangement by a duplication of the gene set spanning trnF to trnS2. In copy 1, the genes from trnF to nad4 were deleted, whereas in copy 2, the genes from nad4l to trnS2 were deleted (see fig. S13).

From node 2 to *Melittostylops*, three gene rearrangement events were inferred: two ordered TDRL events involving 35 genes in the first TDRL (excluding trnI and trnQ) and 36 genes in the second (excluding trnI), and an inversion of trnF (fig. 6b). From node 2 to node 0, a transposition event was inferred constituting a shared rearrangement between *Stylops* and *Eurystylops*, where trnN–trnE–trnA was transposed to between cox3 and trnG (fig. 5). No gene rearrangement events were hypothesized from node 0 to *Eurystylops*. However, from node 0 to *Stylops*, a total of three rearrangements were inferred, an independent transposition of trnA to the 3’ end of trnR (irrelevant if occurred before or after the TDRL), an ordered succession of a TDRL involving 33 genes (excluding trnI, trnV, rrnL and rrnS), followed by a transposition of trnM–nad2–trnW to the 5’ of trnI (fig. 6a and S12). After the TDRL, trnM–nad2–trnW and trnI are contiguous, which is equivalent to a transposition of trnI to between trnW and trnL2 (fig. 5 and 6a).

**Figure 6.**
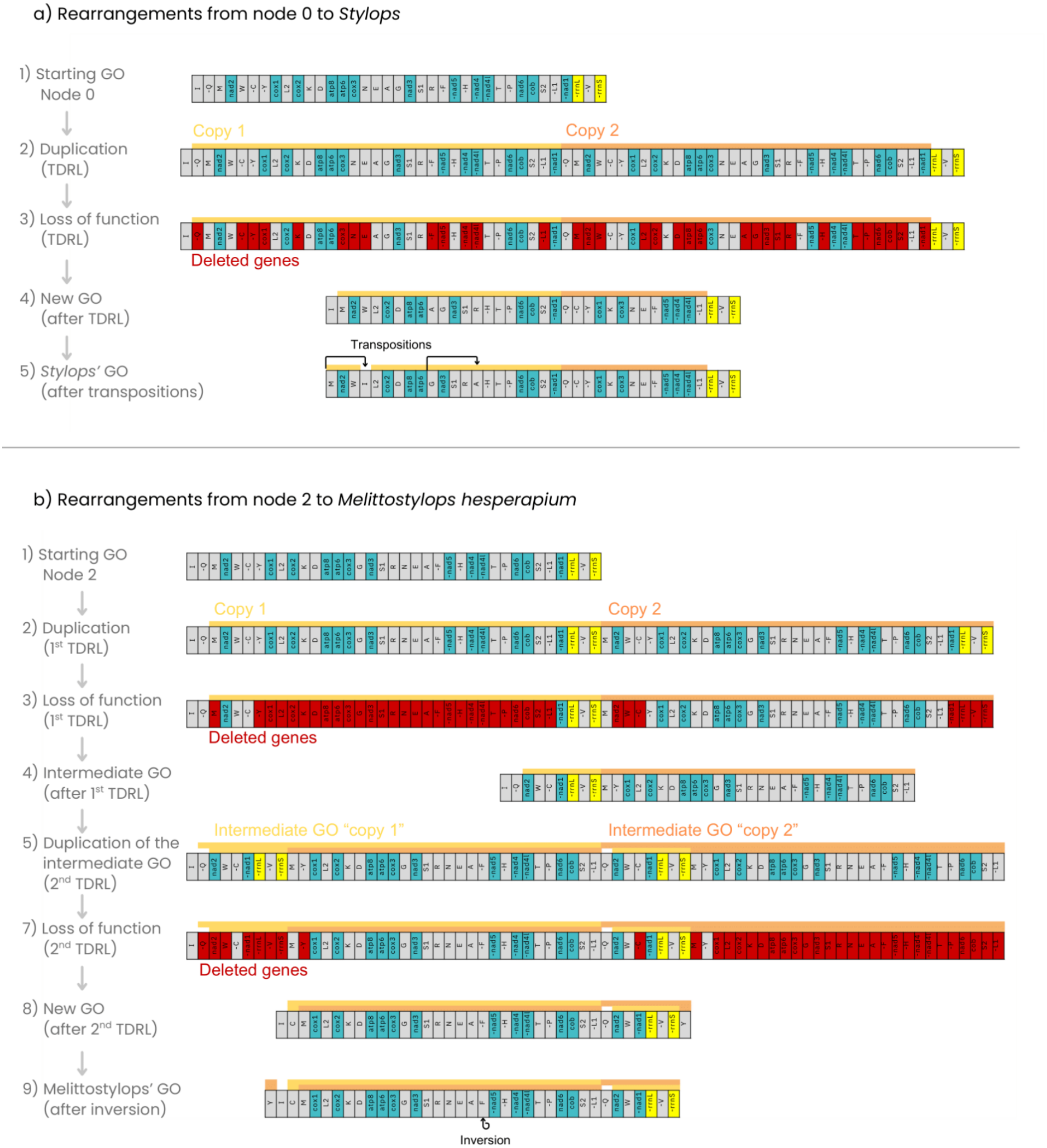
Sequential steps illustrating gene rearrangements in *Stylops* and *Melittostylops*. (a) Gene rearrangements from the ancestral node 0 to *Stylops*, involving TDRL events and transpositions. (b) Two sequential TDRL events from the inferred gene order at node 2 to the gene order observed in *Melittostylops*. For each TDRL, yellow bars indicate the genes from the “copy 1”; orange bars represent genes from the “copy 2” generated by TDRL. In panel (b), bars are stacked to track gene origin: the lower bar corresponds to the first TDRL, and the upper bar to the second. Gene types are represented by colored rectangles: tRNAs (grey), PCGs (blue), rRNAs (yellow) and genes that lost their function (red). Genes in the minority strand indicated with a minus symbol (-).

The synapomorphy for *Stylops* and *Eurystylops* is a candidate for re-evaluation, as node 0 is not consistent. However, despite the highly rearranged gene order observed in *Stylops*, the shared gene order (cox3–trnN) does not require a complex rearrangement to account for its presence in both genera.

### Gene rearrangement in Xenidae

Within Xenidae, the only shared rearrangement inferred is in the branch from node 8 to node 7, where a transposition of trnM to a new position at the 5’ end of trnI was inferred (fig. S12). However, according to our third and fourth criteria, we modified this node since the inversions from node 7 to *Xenos peckii* are invoked to explain transpositions. Furthermore, the inferred transposition of trnM is only useful for TreeREx to justify the following complex inversions in *Xenos peckii,* but not observed directly in the gene order of this species. Therefore, we placed the transposition of trnM at the branch to *Xenos yangi.* Additionally, we replaced the four inferred inversions (fig. S12; fig. S14) with two transpositions (fig. 5): i) transposition of trnQ to a new position at the 3’ end of trnW, and ii) a transposition of trnI to a new position at the 3’ end of trnC. This results in a more realistic rearrangement scenario according to our criteria.

### Gene rearrangement in PCGs and rRNAs

The reduced dataset of PCGs and rRNAs analysed by TreeREx resulted in fewer inferred rearrangement events, with all nodes recovered as consistent except one (*Stylops* + *Eurystylops*). According to our analysis, all PCG or rRNA rearrangements occurred in the terminal branches in the following taxa: *Dipterophagus* (rrnS transposed to between cob and nad1), *Crawfordia* (rrnS transposed to between nad1 and rrnL), *Halictoxenos* (nad5–nad4 transposed to between cob and nad1), *Melittostylops* (nad2 transposed to between cob and nad1), and *Stylops* (multiple PCGs from a TDRL event) (fig. S15) .

## Discussion

### Synapomorphic gene rearrangements

Mitochondrial gene rearrangements are increasingly documented across insect mitogenomes, revealing presence of rearrangements in 20 of the 28 insect orders identified so far. The evidence supports the overall pattern that most rearrangements are synapomorphic and shared by clades at various taxonomic ranks (Cameron, 2025). Recent studies in Orthoptera (Gaugel et al., 2023), Psocodea (Saenz et al., 2021), Thysanoptera (Liu et al., 2023), Hymenoptera (Aydemir & Korkmaz, 2020), and Trichoptera (Ge et al., 2023; Peng et al., 2025) have revealed several synapomorphic rearrangements above, at, and below the family level. More extensive rearrangements, including structural fragmentation into a multipartite genome and non-tandem duplication of the A+T-rich region, have been found particularly among the smaller paraneopteran orders Psocodea (parasitic lice and book lice) and Thysanoptera (thrips) (Chen et al., 2014; Dickey et al., 2015; Song et al., 2019; Cameron, 2025). Furthermore, it has been reported that Hymenoptera is the only order in which no sequenced species retains the ancestral insect gene order (Aydemir & Korkmaz, 2020; Cameron, 2025).

#### Strepsiptera

Although current taxon sampling for Strepsiptera mitogenomes is limited, gene rearrangement analyses reveal that Strepsiptera, like Hymenoptera, lack species that retain the ancestral insect gene order. One gene rearrangement shared across all analysed Strepsiptera is the transposition of trnS1 to a derived position between trnA and trnR, as reported by McMahon et al. (2009). The presence of the same rearrangement in both Mengenillidia and Stylopidia, the earliest dichotomisation within Strepsiptera, suggests it occurred in the mitogenome of their common ancestor to all Strepsiptera. The gene order trnA–trnS1–trnR has so far been observed only in *Mengenilla*.

However, the presence of the gene order trnS1–trnR in all Strepsiptera species may represent a vestige of the original rearrangement involving trnS1. Furthermore, this derived position of trnS1 is absent in other closely related holometabolous insect orders, including *Tribolium castaneum* (Coleoptera), *Neochauliodes fraternus* (Megaloptera), *Dendroleon pantherinus* (Neuroptera), and *Mongoloraphidia harmandi* (Raphidioptera) (see fig. 3). This strongly suggests that the derived position of trnS1 constitutes a synapomorphy for the entire order Strepsiptera from mitogenome morphology.

#### Stylopidia

For the clade comprising *Dipterophagus daci* (Halictophagidae), Xenidae, and Stylopidae, representing the suborder Stylopidia, TreeREx inferred two rearrangements. The first is the transposition of trnA to a position between trnE and trnF, as previously reported by Carapelli et al. (2006). This rearrangement is observed in all analysed Stylopidia, where trnA is located at the 3’ end of trnE, except in the highly rearranged mitogenome of *Stylops* where subsequent rearrangements likely altered trnA’s position (fig. 5 and 6a).

The second inferred event for Stylopidia is a TDRL affecting the ancestral gene order nad1–trnL1–rrnL–trnV–rrnS, resulting in the rearranged order trnL1–rrnS–nad1–rrnL–trnV, as observed in *Dipterophagus daci*. In this case, TreeREx favours the TDRL scenario because it assigns equal weight to transpositions and TDRLs during optimisation. Under this assumption, a single TDRL event is more parsimonious than inferring two independent transpositions of trnL1 and rrnS. However, this interpretation implies a subsequent reversal to the ancestral gene order in Xenidae and Stylopidae (see fig. S12; transposition of rrnS at node 10), an unlikely scenario given that i) gene rearrangements are generally rare in animal mitogenomes, ii) rRNA rearrangements are even rarer than tRNA rearrangements (Boore, 1999; Curole & Kocher, 1999), and iii) reversals coincidentally leading to the exact same ancestral state are generally implausible given the possible number of gene orders.

Instead, we propose a single transposition of trnL1 from the 5’ to the 3’ end of nad1 to explain the gene orders of Xenidae, Stylopidae, and, partially, the gene order of *Dipterophagus daci*. Thus, only two transpositions are inferred for the branch leading to Stylopidia: i) the trnA rearrangement (inferred by TreeREx) and ii) the proposed trnL1 transposition. The trnL1 transposition was first reported by Carapelli et al. (2006) to explain *Xenos vesparum* gene order, and was also observed by Zhang et al. (2021) and Towett-Kirui et al. (2022), without using a rearrangement inference software (e.g. CREx). These transpositions are conserved in Stylopidia except in *Dipterophagus daci, Crawfordia labiata*, *Melittostylops hesperapium*, and *Stylops* spp., where subsequent rearrangements likely altered the position of trnL1 or nad1. However, even for these exceptions, the relative position of trnL1 closer to the 3’ end of nad1 serves as a vestige of the proposed transposition of trnL1.

Rejecting the previously mentioned TDRL scenario requires three transpositions to explain the gene order of *Dipterophagus daci* from node 11: i) the transposition of trnF to a position between trnR and trnN; ii) the transposition of trnS2 to the 5’ end of trnV; and iii) the transposition of rrnS to between trnL1 and nad1. These rearrangements are consistent with Towett-Kirui et al. (2022), who reported six transpositions in total from the ancestral insect gene order to *Dipterophagus daci* (without using any rearrangement software). Our work not only corroborates Towett-Kirui et al.’s (2022) reportings but also tracks down these rearrangements in the evolutionary history of Strepsiptera to three separate internodes.

Finally, no shared rearrangements were inferred for the ancestor of the families Stylopidae + Xenidae, suggesting that these families diverged from a putative gene order that had undergone only three transpositions in different tRNAs during the preceding evolutionary history of Strepsiptera. While no additional synapomorphy from mitogenome morphology was recovered for Xenidae + Stylopidae, their sister-group relationship is strongly supported by molecular and morphological data (Bohart, 1941; Pohl & Beutel, 2005; McMahon et al., 2011; Lähteenaro et al., 2024).

#### Eurystylops + Stylops

Most mitogenomic gene rearrangements in Stylopidae are inferred at terminal branches, with one notable exception, a shared rearrangement between *Eurystylops oenipontana* and *Stylops* spp. This event involves the transposition of a set of tRNA genes (trnN–trnE–trnA) to a position between cox3 and trnG. Despite the overall highly rearranged mitochondrial genome in *Stylops* spp., this rearrangement explains the conserved gene order (cox3–trnN–trnE) uniquely shared between *Stylops* and *Eurystylops*. This observation is consistent with both our mitogenomic phylogenetic results and with nuclear phylogenomic results of Lähteenaro et al. (2024), further supporting the monophyly of *Stylops* + *Eurystylops* with mitochondrial gene order evidence.

Some uncertainty remains regarding the position of trnI in the ancestor of *Stylops* and *Eurystylops* (node 0). This uncertainty originates from the *Eurystylops* assembly, where NOVOPlasty recovered trnI in the expected position as in the ancestral insect mitogenome, but this position was not supported by either GetOrganelle or the coverage plots (fig. S3). This mainly affects the inference of the putative gene order of this specific tRNA in the ancestor at node 0 and its subsequent rearrangement in *Stylops*, but it does not impact the synapomorphy identified for the clade *Stylops* + *Eurystylops*.

#### Stylops

The relatively conserved gene order observed in *Eurystylops* compared to the ancestral insect gene order suggests that the highly rearranged mitochondrial genome found in all analysed *Stylops* species represents a derived and striking synapomorphic condition. This derived state can be primarily attributed to a duplication-loss event and two transpositions, with the duplication-loss event accounting for most of the current gene order in *Stylops* (fig. 7a). Specifically, this duplication-loss event involved the tandem duplication of nearly the entire mitochondrial genome (at least 33 genes), followed by the loss of one copy of each gene. In addition, two transpositions are inferred: one involving the transposition of the genes trnM–nad2–trnW to the 5’ end of trnI, and another involving the transposition of trnA to a position between trnR and trnH. Note how elegantly the TDRL/TDNR model explains the exceptionally rearranged gene order in *Stylops*: at first glance, the comparison with the ancestral insect genome may appear chaotic (fig. 3b), but disregarding the two additional transpositions (arrows from trnA and trnI), and the synapomorphy for Strepsiptera (arrow from trnS1), none of the arrow lines cross each other within the copy blocks (fig. 3b, nad1/trnQ being the breakpoint between the two copy blocks, fig. 6a). Gene order is in fact preserved among the genes retained from each copy block, as predicted by the TDRL/TDNR model.

The question of whether gene losses in duplication–loss events were random (TDRL) or non-random (TDNR) needs to be evaluated independently of TreeREx. The contiguous gene-pairs ATP8–ATP6 and ND4–ND4L are co-transcribed in one polycistronic transcript each in, e.g. *Erthesina fullo* (Heteroptera) (Gao et al., 2016). The conserved adjacency and paired losses in *Stylops* (fig. 6a) may indicate non-randomness, especially given its highly rearranged mitogenome. We hypothesise that each of these contiguous gene-pairs are transcribed in polycistronic transcripts also in *Stylops* and that gene loss following tandem duplication was not fully random. This is an even more relevant issue to consider for the two inferred TDRL events from node 2 to *Melittostylops* as well (fig. 6b). In the first TDRL, a set of 27 genes from trnY to trnL1 is conserved from node 2. In the second TDRL, a set of 26 genes from COX1 to trnL1 is also conserved relative to the gene order of node 2. Such pattern, where nearly the same set of genes retain a conserved order despite undergoing two duplication-loss events, suggests that these gene losses are unlikely to be random. Prior information about RNA transcripts from more species could indicate which gene copies are unlikely to be lost at random in relation to each other.

### Final remarks on gene rearrangement

According to current knowledge of mitochondrial gene rearrangements, there are only three rearrangement types: transpositions, inversions, and inverse transpositions. However, CREx/TreeREx infers transpositions as different from TDRLs even though transpositions are mainly explained by duplication-loss models (Cameron, 2025). We consider that it would be more accurate according to the current understanding of mitochondrial gene rearrangements if the algorithm only inferred the three rearrangement types and did not mix patterns with processes. Furthermore, we consider that when CREx/TreeREx specifies “TDRL”, it can be misleading because gene order data alone cannot determine whether the gene loss was truly random. Therefore, we suggest that gene rearrangement programs should infer transpositions under a duplication-loss model, and rename “TDRL” in these programs to a term that does not imply randomness in the mechanism unless randomness in the loss is explicitly tested.

Despite these conceptual caveats, we acknowledge the strength of using an explicit optimization algorithm like that provided in TreeREx, especially when dealing with large number of taxa with diverse gene orders. Considering the large volume of mitochondrial genomes generated by whole-genome sequencing, and the growing number of rearrangements discovered, algorithmic phylogenetic inference of gene rearrangement evolution will become increasingly important. Further improvements to these algorithms would be both timely and potentially rewarding. A low-hanging fruit would be to implement an evolutionary model that accounts for different rearrangement rates among gene types (PCGs, rRNAs, and tRNAs). Additionally, incorporating a weighting system to reflect the relative likelihood of different rearrangement types, similar to CREx2 (a feature not currently available in TreeREx), would allow specifying, e.g., that transpositions are more likely than inversions. Under well-founded assumptions, such a gene rearrangement model would likely improve accuracy and probably resolve cases in which transpositions are inferred as multiple inversions (e.g., *Xenos peckii*, fig. S12). Because this model is not yet available, we manually adjusted some rearrangement inferences made by TreeREx according to our defined criteria. These hypotheses should be revisited as new tools are developed, our understanding of gene rearrangement evolution improves, and additional mitogenomes become available.

### Assembly and annotation

The assembly of mitochondrial genomes was largely successful, with all 37 mitochondrial genes identified in 55 out of 56 samples. However, complete circularisation was achieved for only 26 mitogenomes, whereas 30 assemblies were lacking the complete A+T-rich region. Among the causes behind a non-circularised genome, likely candidates include i) low sequencing coverage of low complexity, A+T-rich sequences (a consequence of library preparation; Oyola et al., 2012), ii) the difficulty to accurately assemble repetitive regions in the A+T-rich region from short read sequencing (Collins, 2018), and iii) secondary structure of the A+T-rich region (Carapelli et al., 2006; McMahon et al., 2009) since such structures (e.g. hairpins) are difficult to denature for subsequent DNA amplification steps (PacBio, 2022). The challenge in accurately obtaining repetitive regions may be inherent for different reasons, including the library preparation process, the DNA amplification or the short reads assembly methodology.

The failure to obtain complete mitochondrial genomes, particularly due to issues with assembling the complete A+T-rich region, has been reported in other Strepsiptera using various methodologies. In *Xenos yangi*, assembly with MitoZ and NOVOPlasty was unsuccessful, attributed to a lack of overlap at the ends of repetitive sequences (Zhang et al., 2021). In *Dipterophagus daci*, CLC Genomics Workbench was used, and the failure was attributed to variable length in the A+T-rich region (Towett-Kirui et al., 2022). For *Xenos vesparum*, two long PCR reactions were attempted, but trnI, trnQ, and the A+T-rich region could not be recovered. The authors speculated that this might be due to the presence of secondary structural motifs or an extremely long sequence (Carapelli et al., 2006). Similarly, in *Mengenilla australensis*, the A+T-rich region could not be amplified using PCR, likely due to its extreme repetitiveness or folding into secondary structures (McMahon et al., 2009). In contrast, complete mitochondrial genomes have been successfully assembled using long-read PacBio HiFi sequencing for *Xenos peckii* (Castaño et al., 2024) and *Stylops ater* (Bergsten et al., in review), as well as for *Mengenilla moldrzyki*, using 500 bp reads and CLC Genomics Workbench (Niehuis et al., 2012).

The amplification difficulties reported by Carapelli et al. (2006) when targeting the A+T-rich region in *Xenos vesparum* appear to have been well-founded. Recent studies employing long-read sequencing have revealed that *Stylops ater* possesses an exceptionally long A+T-rich region, nearly 9,000 bp in length (Bergsten et al., in review). This is very unusual compared with well-studied insect species, where the A+T-rich region ranges from approximately 350 bp in butterflies of the genus *Jalmenus* to 4,601 bp in *Drosophila melanogaster* (Zhang & Hewitt, 1997). Our new assemblies also indicate the presence of extremely long A+T-rich regions in some species. The largest mitogenome assembly obtained from *Stylops cornii* includes an A+T-rich region spanning 15,797 bp, slightly exceeding the average size of the coding region in our assemblies (∼14,210 bp). This finding should be interpreted cautiously, given the potential technical limitations affecting the accurate assembly of such repetitive and structurally complex regions from short read sequences (discussed below). However, long A+T-rich regions have also been reported in other parasitic insects, such as the wasp *Nasonia vitripennis*, which possesses an A+T-rich region of 7,665 bp (Lin et al., 2021). The most commonly invoked explanation for such extended A+T-rich regions involves replication errors which may lead to the duplication of repetitive elements (Broughton & Dowling, 1994; Lin et al., 2021). The functional significance remains unclear, though some have speculated that these long A+T-rich regions may serve as a more efficient origin of replication than a short one, a hypothesis that remains to be tested (Lin et al., 2021).

The gene content and total coding length of the animal mitogenome are generally conserved across taxa (DeSalle et al., 2017), a pattern that is consistent with our findings. In our assemblies, the average combined length of all 37 mitochondrial genes was approximately 14,210 bp, with minimal variation among species. In contrast, the A+T-rich region contributes substantially to variation in total mitogenome size. Notably, the A+T-rich region length can also vary within species, as intraspecific differences in repeat copy number have been reported (Ji et al., 2019).

In the case of *Stylops ater*, a comparison between the assembly using PacBio HiFi long reads and the assembly using short-read data from a different specimen reveals a 2,551 bp difference in the A+T-rich region length. This raises the question of whether such discrepancies reflect genuine intraspecific variation or simply technical limitations in assembling repetitive elements with short reads. The latter is plausible, given that repeat units can range from 200–400 bp or more in insects (Wang et al., 2015), overlapping the length of typical Illumina paired-end reads (∼300 bp). However, in this case, we suggest that the variation is likely biological, since NOVOPlasty attempts to address this issue. It resolves these regions by filtering and analysing repeats separately, and if the repeat unit is smaller than the read fragment size, the A+T-rich region can be successfully assembled (Dierckxsens et al., 2016), as occurred in one short-read assembly of *S. ater* resulting in a circularised genome. Furthermore the A+T-rich region shows high coverage of mapped reads, mostly ranging between ∼5,000 and 15,000 reads per site. This read coverage is comparable to the read coverage of the coding region which speaks against nuclear mitochondrial DNA (NUMTs) interference as NUMT reads occur at low relative frequencies compared to authentic mtDNA reads (Sturk-Andreaggi et al., 2022). However, the coverage across this A+T region is not uniform, two distinct peaks exceed 20,000 reads/base at approximately the positions 1,3 Kb and 21 Kb. This well-defined difference in coverage within the A+T-rich region may indicate the presence of an unidentified artefact.

The presence of all 37 mitochondrial genes in 55 out of 56 assemblies and the same gene order in all *Stylops* species is strong evidence that the mitogenome gene order was reliably obtained. However, annotation of the mt genes required a combination of automated tools (MITOS2, MITOS, ARWEN, and tRNA-Scan) and manual curation, particularly for the ATP8 gene. Automated annotators can fail to detect ATP8, a phenomenon also observed in other taxa such as bivalves and flatworms (Egger et al., 2017). MITOS2, for instance, failed to identify ATP8 in 44 Strepsiptera samples in our study. This is likely due to the gene’s short length (∼150 bp) and high sequence variability (Monnens et al., 2020; Ghiselli et al., 2021), along with the potential effect of a low representation of Strepsiptera mt genes in the reference databases. However, the identification with MITOS and the overlapping region between ATP8 and ATP6 (a conserved feature across Strepsiptera) facilitated the identification and validation of ATP8 in all specimens. This highlights the importance of exhaustive annotation protocols, including automated annotation protocols followed by manual curation (Egger et al., 2017). We suggest the use of multiple annotation tools, mainly MITOS and MITOS2 on Galaxy, since those were the ones that yielded the most complete annotations. Special care should be taken to confirm the absence of genes involved in critical metabolic pathways, such as oxidative phosphorylation, which is responsible for producing the majority of cellular energy in eukaryotic organisms (Saraste, 1999; Tao et al., 2014).

The only exception to complete gene recovery was observed in *Kinzelbachus friesei*, where five mitochondrial genes (rrnS, rrnL, and three tRNAs) were missing from the assembled contig. The read coverage plots revealed uneven coverage across the assembly, characterized by multiple peaks and valleys. The lowest coverage (<100 reads) occurred at the 3′ end of the NAD1 gene. This region is expected to contain the rrnL, trnV, and rrnS genes, which were not recovered. The uneven coverage suggests the DNA was likely degraded and the short-read data suboptimal. This is consistent with the fact that the sample was over 25 years old and preserved as a pinned specimen. Not until a fresh sample becomes available will it be possible to clarify the mitogenomic composition of *K. friesei*.

The A+T content of assembled mitochondrial sequences in Strepsiptera (∼83%) is consistent with values reported in other species from this order. The overall A+T composition of the mitochondrial genome is typically higher than that observed in its genes. This is primarily due to the presence of the long non-genic A+T-rich region, biasing the overall mitogenome. The A+T content varies considerably across insect orders, ranging from approximately 64% in Isoptera to 86.7% in Hymenoptera (Silvestre et al., 2008; Cameron et al., 2012; Cameron, 2014). Within this spectrum, Strepsiptera falls toward the higher end. The closest relative of Strepsiptera is Coleoptera but beetle mitochondrial genomes generally show a lower A+T range of 65–78% (Sheffield et al., 2009; Cameron, 2014). The high A+T content observed in Strepsiptera and Hymenoptera represents a mitogenomic characteristic that may have functional consequences for mtDNA stability and replication processes. The importance of elevated A+T content lies in the reduced thermodynamic stability of A+T-rich double-stranded DNA compared with G+C-rich regions (Magnan & Bates, 2015). The replication origin in metazoan mitochondria is typically located within an A+T-rich region (Goddard & Wolstenholme, 1980; Bronstein et al., 2018), as reduced duplex stability facilitates strand separation during the initiation of genome replication. In addition, a study in *Escherichia coli* shows that replication error hotspots in the genome are unevenly distributed and tend to occur in regions with reduced thermal stability (i.e., A+T-rich sequences), repetitive stretches of single nucleotides, and sequences capable of forming secondary structures (e.g. cruciform structures; Hasenauer et al., 2024). Collectively, these features suggest that elevated A+T content (as seen in Strepsiptera and Hymenoptera) may be associated with increased replication errors, potentially increasing the likelihood of slippage mispairing and promoting tandem duplications followed by gene deletions, ultimately leading to gene rearrangements.

### Phylogeny of Stylopidae

#### Methodological considerations

We observed substitution saturation (defined as reaching a plateau) in 3rd codon positions of protein-coding genes only in the full Strepsiptera dataset, and only when plotting uncorrected versus model-based distances (fig. S16c). This was not observed for 1st + 2nd codon positions (fig. S16a,b), for the dataset limited to *Stylops* spp. (fig. S16b,d) or when plotting uncorrected versus inferred tree-based distances (fig. S17). With therefore limited justification, exclusion of third codon positions, as commonly recommended in the literature (Swofford et al., 1996; Sullivan & Swofford, 1997; Duchêne et al., 2022), did not affect the overall tree topology of Stylopidae, with all phylogenies showing stable and consistent relationships across analyses. Relationships within *Stylops* were less stable, but inclusion or exclusion of third codon positions did not stand out as a greater explanatory factor than other parameters varied (fig. S1).

Regarding tRNA genes, although each individual tRNA is a small gene contributing relatively few characters (∼60–70 nucleotides each), they are generally conserved and useful for reconstructing relationships among distantly related species when combined (Simon et al., 1994). Nevertheless, tRNA genes are often excluded from mitogenomic phylogenetic studies without clear justification (e.g. Wang et al., 2017; Tang et al., 2019; but see Li et al., 2017 and Urantowka et al., 2017 for exceptions). In our analyses, we did not observe a clear pattern indicating that the inclusion or exclusion of tRNA genes greatly affected phylogenetic results. Therefore, given their unambiguous homology and the substantial increase in character data they provide collectively, we consider them valuable characters to include when reconstructing mitochondrial genome phylogenies. In addition, excluding *both* third codon positions and tRNAs reduced the resolution and stability of the tree topology. Analysis 7 placed *Hylecthrus rubi* as sister to all other Stylopidae genera and not grouped with *Crawfordia labiata*, while Analysis 8 resulted in a paraphyletic Stylopidae, placing *Dipterophagus daci* as sister to *Halictoxenos tumulorum*. These findings rather support the importance of including tRNAs and 3rd codon positions for a more robust phylogenetic reconstruction.

#### Phylogeny of Stylopidae

We present the most taxonomically comprehensive molecular phylogeny of Stylopidae to date, including representatives from seven of the nine recognised genera (excluding the most recently described *Rozenia*, Straka et al., 2014, and *Chrysostylops,* Benda et al., 2024). This analysis incorporates all 37 mitochondrial genes for each Stylopidae species, except for *Kinzelbachus friesei*, for which 29 mitochondrial genes were available. Previous phylogenetic studies relevant to intergeneric relationships within Stylopidae have either included fewer genes, fewer Stylopidae taxa or both (McMahon et al 2009; Jůzová et al., 2015; Benda et al. 2021; Lähteenaro et al., 2024). Thus, our dataset provides an improved balance of gene and genus coverage for reconstructing Stylopidae relationships.

Our analyses yielded strong node support and a stable topology consistent with Lähteenaro et al. (2024), who recovered *Stylops* as sister to *Eurystylops*, with *Kinzelbachus* forming a clade sister to these genera, and *Halictoxenos* positioned as sister to these four. Some earlier studies also hypothesised that *Stylops* is sister to *Eurystylops* (Bohart, 1941, 1943), but other hypotheses have been proposed as well (see Lähteenaro et al. 2024). Our results also agree with Pohl & Beutel (2005), who found *Stylops* and *Halictoxenos* to be more closely related to each other than to *Crawfordia* or *Hylecthrus*, based on morphological and ecological characters. While the phylogenetic positions of *Crawfordia* and *Hylecthrus* were unresolved in previous studies, our analysis recovered them as a clade but with lower node support compared to other clades in Stylopidae. Sampling the mitogenome of the recently described *Chrysostylops australiensis* Benda & Straka, 2024 should be prioritised as Benda et al (2024) found strong morphological evidence for the reinstated tribe Hylecthrini (*Hylecthrus* + *Chrysostylops*), parasitizing bees in the family Colletidae. Including *Chrysostylops* could help break up one of the two long branches, test the monophyly of Hylecthrini and potentially resolve with greater confidence the affinity of *Crawfordia*.

However, conflicts with earlier studies remain, particularly with those that included few Stylopidae taxa as outgroups. For example, Benda et al. (2021) recovered a clade formed by *Crawfordia* + *Melittostylops* as sister to *Stylops* + *Halictoxenos*, whereas our topology places *Stylops* + *Melittostylops* in a clade sister to *Halictoxenos*, with *Crawfordia* more distantly related. We attribute this discrepancy primarily to the taxon sampling in Benda et al. (2021) focused on Xenidae where few outgroup terminals represented Stylopidae. This introduces a sampling bias, resulting in substitution model parameters being estimated mainly from Xenidae sequences, which may affect the inferred relationships among Stylopidae genera. Another possible cause of the discrepancy is the choice of phylogenetic markers. Benda et al. (2021) analysed a set of six genes, one mitochondrial (COI) and five nuclear genes, in contrast to our dataset with 37 mitochondrial genes.

Further discrepancies are evident when compared with Jůzová et al. (2015), where phylogenies reconstructed using mitochondrial COI and the nuclear gene EF1, recovered *Stylops* as sister to a clade comprising *Kinzelbachus* + *Eurystylops* with low support. This result was also observed in Lähteenaro et al. (2024) when third codon positions were excluded. When three genes (COI, NADH, and EF1) were analysed together, Jůzová et al. (2015) recovered *Kinzelbachus* as sister to all other Stylopidae, and a polytomy of *Eurystylops* and *Stylops*, along with a clade containing *Halictoxenos*, *Crawfordia*, and *Melittostylops*. A common denominator is the uncertain sister-group relationship of *Kinzelbachus*, whose phylogenetic position changes in both previous sensitivity analyses (Jůzová et al., 2015; Lähteenaro et al., 2024). We managed to stabilize the position of *Kinzelbachus* in our sensitivity analyses, but it is worth noting that all three studies are based on the same DNA extract and voucher for *Kinzelbachus friesei*. Together with the evidence of a uniquely incomplete mitogenome assembly among our 56 samples, lacking five genes, and showing spurious read coverage (fig. S6), we suspect the data quality from this sample is suboptimal, and efforts should be made to sample a new representative of *Kinzelbachus*.

While we have no reason to suspect suboptimal data quality for *Halictoxenos*, this taxon deserves a mention of caution for other reasons. *Halictoxenos* constitutes the longest branch within Stylopidae in all molecular phylogenetic studies in which it has been included (Jůzová et al., 2015; Benda et al., 2021; Lähteenaro et al., 2024; this study). It is evident from our Analysis 8, where *Halictoxenos* attracts *Dipterophagus daci* to be nested within Stylopidae, that its branch is long enough to cause artificial long-branch attraction problems under certain conditions. This necessitates extra caution regarding spurious placements involving *Halictoxenos* and also raises interesting research questions about why this genus has experienced an elevated substitution rate compared to other Stylopidae taxa.

Our phylogenetic reconstruction of *Stylops* species based on mitochondrial genomes (fig. S1) is largely congruent with the phylogeny recovered from the much larger nuclear genomes (Lähteenaro et al, 2024). Species groups are recovered identically, except for the uncertainty in placing *Stylops elongatus* in either the *cressoni* or *childreni* species group. In Lähteenaro et al. (2024), *S. elongatus* is sister to the remaining species and is the most divergent member of the *cressoni* species group. Relationships between species groups are congruent, except for the relative positions of the *melittae* and *hamella* species groups, the *nubeculae* and *advarians* species groups and the uncertain position of the *ater* species group. The sensitivity analyses of Lähteenaro et al. (2024) also revealed some uncertainty regarding the position of the *melittae* species group and the support for a key node excluding the *nubeculae* species group from the clade including the *advarians* species group, indicating a correlation between mito-nuclear discordance and some ambiguity in the nuclear signal. While the resolutions recovered by the nuclear genome must be considered superior, and more nodes were maximally supported across all types of analyses as expected, the mitochondrial genome provides an accurate and support-balanced approximation of the nuclear phylogeny. Conflicting nodes were clearly identified as unstable in the sensitivity analysis (fig. S1), and none of the maximally supported nodes across all or nearly all analyses conflicted with the nuclear phylogeny (Lähteenaro et al., 2024).

## Conclusions

We newly assembled and annotated the mitogenomes of 52 Strepsiptera species with a focus on the family Stylopidae. We investigated gene order in all available mitogenomes of the order, and inferred gene rearrangement events throughout their evolutionary history. Strepsiptera mitogenomes are characterised by an unusually high number of gene order rearrangements, with no sequenced species to date retaining the ancestral insect gene order. We identified four clades presenting synapomorphic gene rearrangements, these rearrangements strengthen the evidence for the monophyly of Strepsiptera, Stylopidia, *Eurystylops* + *Stylops* and *Stylops*.

All species of the Holarctic genus *Stylops*, the most diverse genus of Strepsiptera, are characterised by an exceptionally and identically rearranged mitogenome involving the majority of protein-coding genes. Except for two additional single tRNA transpositions, this highly rearranged gene order can be parsimoniously explained by a single tandem duplication followed by random or non-random loss (TDRL/TDNL) event that affected nearly the entire mitogenome in the ancestor of *Stylops*.

Although software tools such as TreeREx (Bernt et al., 2008) have proved useful for reconstructing rearrangement events within a phylogenetic framework, we note substantial limitations in currently available algorithms. Future developments towards more sophisticated, model-based approaches will be necessary to better capture the complexity of mitochondrial gene order evolution. Further research is also required to understand the conditions under which selection on mitochondrial gene order is relaxed, a phenomenon that appears to occur non-randomly across insect taxa. Our results from Strepsiptera mitogenomes strengthen the hypothesis that a parasitic lifestyle may represent one such condition (Cameron, 2014), an idea that has been previously suggested but remains quantitatively unsubstantiated (Castro et al., 2002; Dowton et al., 2009).

Finally, mitochondrial genomes still have an important role to play in the age of phylogenomics, including in integrated “holo-phylogenomics” (mitochondrial + nuclear genomes) (Cameron, 2025). Our phylogenetic reconstruction of Stylopidae genera using the complete set of 37 mitochondrial genes was largely stable and strongly supported across our sensitivity analyses. The relationship between species groups in *Stylops* were also largely congruent with those based on nuclear genomic datasets. Step-by-step the Strepsiptera tree of life is taking shape with the help of morphological data (Pohl, 2002; Pohl & Beutel, 2005; Bravo et al., 2009; Pohl et al., 2021), smaller concatenated gene datasets (McMahon et al., 2011; Jůzová et al., 2015; Benda et al. 2021), mitochondrial genomes including “mitogenome morphology” (this study), and nuclear genomic datasets (Lähteenaro et al., 2024).

## Acknowledgements

The genomic raw data used to assemble mitochondrial genomes were originally produced with support from the National Genomics Infrastructure in Genomics Production Stockholm funded by Science for Life Laboratory, the Knut and Alice Wallenberg Foundation and the Swedish Research Council. The computations and data handling on UPPMAX (Uppsala University) and Dardel (PDC Center for High Performance Computing, KTH Royal Institute of Technology), were enabled by resources provided by the National Academic Infrastructure for Supercomputing in Sweden (NAISS) and the Swedish National Infrastructure for Computing (SNIC), partially funded by the Swedish Research Council through grant agreement no. 2022-06725. We are grateful for technical support, assistance and guidance to Matthias Bernt, usegalaxy.eu team, Martin Pippel, Marika Maranzano, and Johan Nylander.

## Funding

This study was supported with funding from the Swedish Taxonomy Initiative to JB (Dha 2019.4.3-7 and Dha 2019.4.3-218), from the Czech Science Foundation grant 20-14872S to JS, from the Ministry of Culture of the Czech Republic (DKRVO 2024-2028/5.I.c, National Museum, 00023272) to DB, and from Friends of the Swedish Museum of Natural History (Riksmusei vänner) to CLR.

## Author contributions

Carlos Leyton Rotella: Investigation (lead); Data curation (lead); Formal Analysis (lead); Writing – Original Draft Preparation (lead); Figures design and preparation (lead);

Meri Lähteenaro: Resources (lead); supervision (supporting); Writing – Original Draft Preparation (supporting);

Daniel Benda: Resources (supporting); writing – review and editing (supporting); Jakub Straka: Resources (supporting); writing – review and editing (supporting);

Johannes Bergsten: Conceptualization (lead); supervision (lead); funding acquisition (lead); project administration (lead); Writing – Original Draft Preparation (supporting)

## Data availability

All newly assembled and annotated mitochondrial genomes are made available in Genbank (Accession codes: xxx-yyy). The concatenated alignment with gene partitions defined used for the phylogenetic inference, and TreeREx input gene order files are made available in fasta format at Figshare/Dryad (DOI:10.6084/m9.figshare.32654457).

## Competing interest

The authors have no relevant financial or non-financial interests to disclose.

## Ethics statement

Ethical approval was not required for the execution of this research.

## Notes

### Competing Interest Statement

The authors have declared no competing interest.

