## Supplementary material for "Mitochondrial gene rearrangements in Strepsiptera and phylogeny of the family Stylopidae"

#### Supplementary tables

**Table S1.** List of Strepsiptera specimens used in this study. For each specimen, we provide the identification code (ID) or accession number (AN), the family, species name, whether the mitogenome assembly was circularised ("Yes" or "No") by NOVOPlasty, and the source of the mitogenome. “N/A” indicates specimens for which circularisation was not assessed because the mitogenome sequence was obtained from a previously published study. Specimens labelled as "This study" [Genbank accession codes to be added] were newly assembled for this work.

| ID/AN | Family | Species | NOVOPlasty circularised | Mitogenome assembly |
| --- | --- | --- | --- | --- |
| CLa2 | Stylopidae | *Crawfordia labiata* | Yes | This study |
| EDu1 | Stylopidae | *Eurystylops oenipontana* | No | This study |
| HSTu13 | Stylopidae | *Halictoxenos tumulorum* | Yes | This study |
| YHpu1 | Stylopidae | *Hylecthrus rubi* | No | This study |
| UCl1 | Stylopidae | *Kinzelbachus friesei* | No | This study |
| MsHa1 | Stylopidae | *Melittostylops hesperapium* | No | This study |
| SCr7 | Stylopidae | *Stylops advarians* | No | This study |
| SH9353 | Stylopidae | *Stylops ater* | Yes | This study |
| ptg000001c | Stylopidae | *Stylops ater* | N/A | Bergsten et al. in rev. |
| MA0278 | Stylopidae | *Stylops aterrimus* | Yes | This study |
| SMb8 | Stylopidae | *Stylops bipunctatae* | No | This study |
| SIe13 | Stylopidae | *Stylops bruneri* | Yes | This study |
| SVc17 | Stylopidae | *Stylops childreni* | No | This study |
| SIt7 | Stylopidae | *Stylops claytoniae* | No | This study |
| SCo1 | Stylopidae | *Stylops cornii* | No | This study |
| SKr1 | Stylopidae | *Stylops crawfordi* | No | This study |
| SCs1 | Stylopidae | *Stylops cressoni* | No | This study |
| SDe9 | Stylopidae | *Stylops dalii* | Yes | This study |
| SFsG4 | Stylopidae | *Stylops deserticola* | Yes | This study |
| SLn2 | Stylopidae | *Stylops elongatus* | No | This study |
| SEr10 | Stylopidae | *Stylops erigeniae* | No | This study |
| SBc1 | Stylopidae | *Stylops gwynanae* | Yes | This study |
| SFc1 | Stylopidae | *Stylops hamella* | Yes | This study |
| SNa12 | Stylopidae | *Stylops hartfordensis* | Yes | This study |
| SSr2 | Stylopidae | *Stylops hippotes* | Yes | This study |
| MA0412 | Stylopidae | *Stylops japonicus* | Yes | This study |
| SAcg3 | Stylopidae | *Stylops lusohispanicus* | Yes | This study |

| | | | | |
|---|---|---|---|---|
| Ssp84 | Stylopidae | *Stylops madrilensis* | Yes | This study |
| SLi2 | Stylopidae | *Stylops maxillaris* | No | This study |
| SMsp1 | Stylopidae | *Stylops melittae* | Yes | This study |
| SOr2 | Stylopidae | *Stylops moniliaphagus* | Yes | This study |
| SMr1 | Stylopidae | *Stylops multiplicatae* | No | This study |
| SSa1 | Stylopidae | *Stylops nassonowi* | Yes | This study |
| SFu73 | Stylopidae | *Stylops nevinsoni* | Yes | This study |
| SCd1 | Stylopidae | *Stylops nubeculae* | No | This study |
| SDi1 | Stylopidae | *Stylops obsoletus* | Yes | This study |
| SNc4 | Stylopidae | *Stylops polemonii* | No | This study |
| SCl6 | Stylopidae | *Stylops praecocis* | No | This study |
| Sms1 | Stylopidae | *Stylops praecocis* | No | This study |
| SPr25 | Stylopidae | *Stylops praecocis* | No | This study |
| SBa2b | Stylopidae | *Stylops praecocis* | No | This study |
| SAe7 | Stylopidae | *Stylops salamancanus* | No | This study |
| SE2811 | Stylopidae | *Stylops sapmiensis* | Yes | This study |
| KZ163 | Stylopidae | *Stylops serotinus* | No | This study |
| Ssp2 | Stylopidae | *Stylops* sp. | Yes | This study |
| STr1 | Stylopidae | *Stylops* sp. | Yes | This study |
| SRg1 | Stylopidae | *Stylops* sp. | No | This study |
| SAc1 | Stylopidae | *Stylops* sp. aff. *liliputanus* ex. *verticalis* | Yes | This study |
| SAc6 | Stylopidae | *Stylops* sp. aff. *lusohispanicus* | Yes | This study |
| SNs5 | Stylopidae | *Stylops* sp. aff. *nassonowi nasuta* | Yes | This study |
| SNs4 | Stylopidae | *Stylops* sp. aff. *nassonowi nasuta* | No | This study |
| SDo1 | Stylopidae | *Stylops* sp. aff. *nassonowi nasuta* | No | This study |
| SMi46 | Stylopidae | *Stylops spreta* | No | This study |
| SBi1 | Stylopidae | *Stylops subcandidae* | No | This study |
| SH9379 | Stylopidae | *Stylops thwaitesi* | Yes | This study |
| MA0410 | Stylopidae | *Stylops yamatonis* | Yes | This study |
| XPo13 | Xenidae | *Brasixenos* sp. | No | This study |
| PaEr9_7 | Xenidae | *Paraxenos erberi* | No | This study |
| CM079275 | Xenidae | *Xenos peckii* | N/A | Castaño et al. 2024 |
| DQ364229 | Xenidae | *Xenos vesparum* | N/A | Carapelli et al. 2006 |
| MW222190 | Xenidae | *Xenos yangi* | N/A | Zhang et al. 2021 |
| NC067052 | Xenidae | *Xenos yangi* | N/A | Dong et al. 2022 |
| NC058598 | Halictophagidae | *Dipterophagus daci* | N/A | Towett-Kirui et al. 2021 |
| GU188852 | Mengenilidae | *Mengenilla australiensis* | N/A | McMahon et al. 2009 |
| NC018545 | Mengenilidae | *Mengenilla moldrzyki* | N/A | Niehuis et al. 2021 |

**Table S2.** Summary statistics for newly assembled mitochondrial genomes of Strepsiptera. ID indicates the identification code as in Table S1. Assembled genome size (bp) refers to the total length of the assembled mitochondrial genome in base pairs. Assembled genome (AT%) is the proportion of adenine (A) and thymine (T) nucleotides in the whole genome. Sum of genes size (bp) represents the cumulative length of all annotated genes (protein-coding genes, rRNAs, and tRNAs). All genes (AT%) refers to the AT content calculated across all annotated genes.

| ID | Species | Genome size (bp) | Assembled genome (AT%) | Sum of genes size (bp) | All genes (AT%) |
|---|---|---|---|---|---|
| CLa2 | *Crawfordia labiata* | 15072 | 82.85 | 14232 | 82.55 |
| EDu1 | *Eurystylops oenipontana* | 20648 | 87.02 | 14081 | 83.28 |
| HSTu13 | *Halictoxenos tumulorum* | 14320 | 81.14 | 14183 | 81.12 |
| YHpu1 | *Hylecthrus rubi* | 14506 | 81.87 | 13738 | 81.13 |
| UCl1 | *Kinzelbachus friesei* | 13604 | 84.99 | 11127 | 83.44 |
| MsHa1 | *Melittostylops hesperapium* | 19286 | 80.05 | 14182 | 80.38 |
| SCr7 | *Stylops advarians* | 15041 | 82.97 | 14210 | 82.77 |
| SH9353 | *Stylops ater* | 21178 | 85.03 | 14186 | 81.50 |
| MA0278 | *Stylops aterrimus* | 24894 | 87.04 | 14244 | 82.25 |
| SMb8 | *Stylops bipunctatae* | 15288 | 82.32 | 14182 | 81.87 |
| SIe13 | *Stylops bruneri* | 14851 | 82.77 | 14208 | 82.50 |
| SVc17 | *Stylops childreni* | 16737 | 84.70 | 14252 | 83.53 |
| SIt7 | *Stylops claytoniae* | 16163 | 82.71 | 14200 | 82.49 |
| SCo1 | *Stylops cornii* | 30032 | 87.57 | 14235 | 83.59 |
| SKr1 | *Stylops crawfordi* | 15424 | 82.46 | 14267 | 82.08 |
| SCs1 | *Stylops cressoni* | 15381 | 80.55 | 14248 | 80.39 |
| SDe9 | *Stylops dalii* | 15012 | 82.63 | 14188 | 81.99 |
| SFsG4 | *Stylops deserticola* | 14609 | 82.19 | 14271 | 82.17 |
| SLn2 | *Stylops elongatus* | 16544 | 85.60 | 14212 | 83.92 |
| SEr10 | *Stylops erigeniae* | 14561 | 83.08 | 14087 | 82.75 |
| SBc1 | *Stylops gwynanae* | 21963 | 82.88 | 14268 | 80.07 |
| SFc1 | *Stylops hamella* | 15662 | 83.10 | 14174 | 82.31 |
| SNa12 | *Stylops hartfordensis* | 15075 | 82.85 | 14210 | 82.51 |
| SSr2 | *Stylops hippotes* | 17396 | 83.88 | 14250 | 82.91 |
| MA0412 | *Stylops japonicus* | 17506 | 84.81 | 14221 | 83.18 |
| SAcg3 | *Stylops lusohispanicus* | 18952 | 85.92 | 14149 | 84.01 |
| Ssp84 | *Stylops madrilensis* | 25959 | 87.15 | 14225 | 82.87 |
| SLi2 | *Stylops maxillaris* | 20950 | 86.28 | 14196 | 83.23 |
| SMsp1 | *Stylops melittae* | 14523 | 81.59 | 14187 | 81.38 |
| SOr2 | *Stylops moniliaphagus* | 20965 | 85.52 | 14283 | 83.46 |

| | | | | | |
|---|---|---|---|---|---|
| SMr1 | *Stylops multiplicatae* | 19114 | 83.97 | 14244 | 82.87 |
| SSa1 | *Stylops nassonowi* | 20544 | 85.14 | 14232 | 82.15 |
| SFu73 | *Stylops nevinsoni* | 16478 | 83.97 | 14212 | 82.71 |
| SCd1 | *Stylops nubeculae* | 15583 | 84.44 | 14218 | 83.47 |
| SDi1 | *Stylops obsoletus* | 28760 | 88.64 | 14228 | 82.91 |
| SNc4 | *Stylops polemonii* | 16418 | 84.85 | 14194 | 83.49 |
| SCl6 | *Stylops praecocis* | 17735 | 84.80 | 14249 | 82.97 |
| SPr25 | *Stylops praecocis* | 19691 | 85.47 | 14247 | 82.95 |
| Sms1 | *Stylops praecocis* | 17642 | 84.75 | 14237 | 82.97 |
| SBa2b | *Stylops praecocis* | 21539 | 86.13 | 14247 | 82.94 |
| SAe7 | *Stylops salamancanus* | 14358 | 83.59 | 14208 | 83.46 |
| SE2811 | *Stylops sapmiensis* | 15983 | 84.04 | 14195 | 83.05 |
| KZ163 | *Stylops serotinus* | 29388 | 83.86 | 14201 | 83.49 |
| Ssp2 | *Stylops* sp. | 17767 | 85.61 | 14197 | 84.07 |
| STr1 | *Stylops* sp. | 15773 | 83.48 | 14266 | 82.48 |
| SRg1 | *Stylops* sp. | 15896 | 83.41 | 14244 | 82.87 |
| SAc1 | *Stylops* sp. aff. *liliputanus* ex. *verticalis* | 15698 | 85.65 | 14172 | 84.67 |
| SAc6 | *Stylops* sp. aff. *lusohispanicus* | 14975 | 84.89 | 14221 | 84.33 |
| SDo1 | *Stylops* sp. aff. *nassonowi nasuta* | 20544 | 85.14 | 14232 | 82.15 |
| SNs5 | *Stylops* sp. aff. *nassonowi nasuta* | 23112 | 85.91 | 14245 | 82.26 |
| SNs4 | *Stylops* sp. aff. *nassonowi nasuta* | 19232 | 84.90 | 14250 | 82.27 |
| SMi46 | *Stylops spreta* | 21445 | 84.87 | 14112 | 81.49 |
| SBi1 | *Stylops subcandidae* | 20637 | 86.70 | 14262 | 82.79 |
| SH9379 | *Stylops thwaitesi* | 16694 | 82.47 | 14308 | 82.46 |
| MA0410 | *Stylops yamatonis* | 20676 | 83.80 | 14232 | 81.64 |
| XPo13 | *Brasixenos* sp. | 19683 | 76.90 | 14340 | 77.64 |
| PaEr9_7 | *Paraxenos erberi* | 16315 | 78.92 | 14201 | 78.53 |

### Supplementary figures

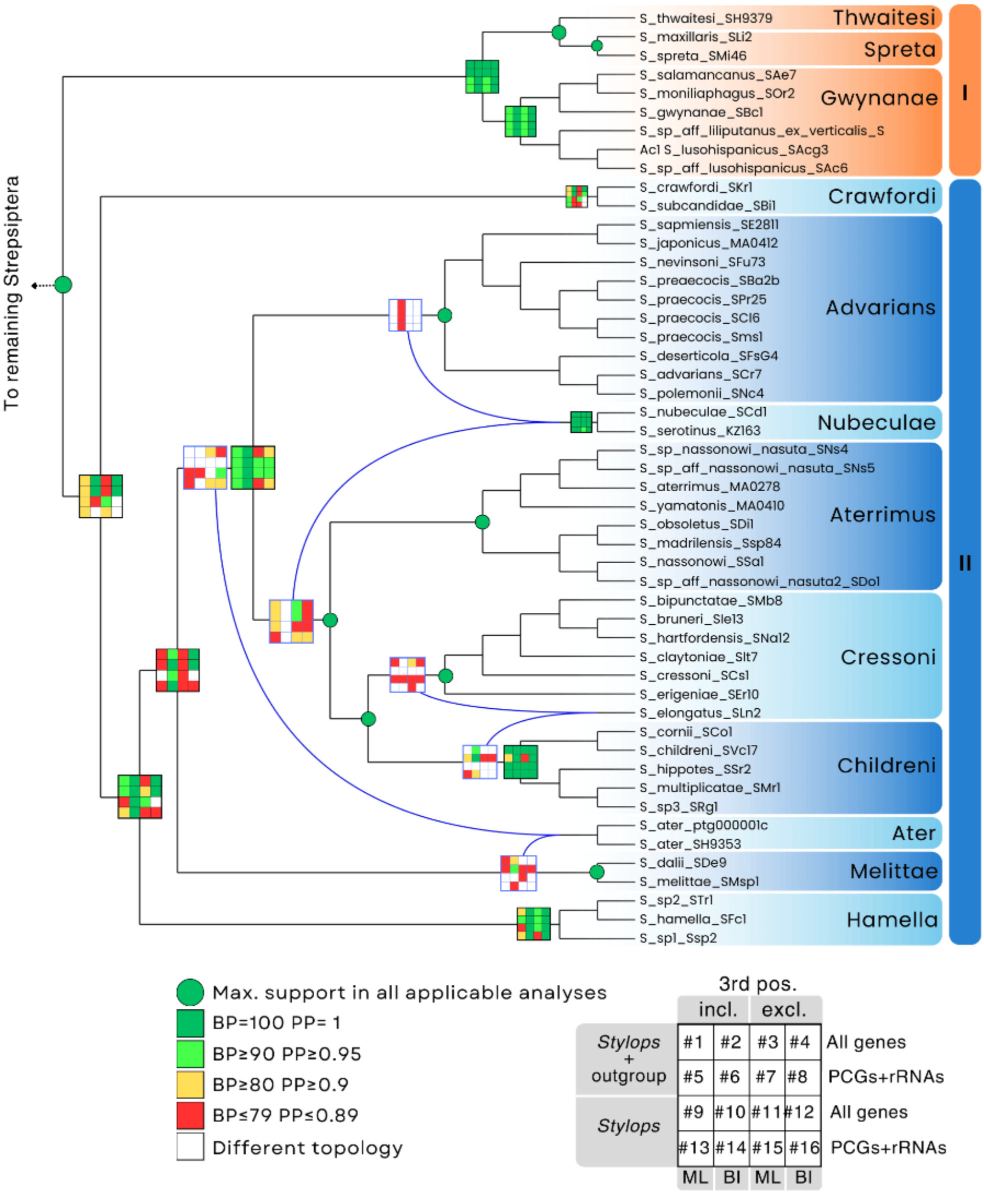


**Figure S1. Cluster network of *Stylops* species estimated by Dendroscope from the sixteen phylogenetic analyses using mitochondrial genomes.** The cluster network consensus shows clades that were recovered by at least 20% of the sixteen phylogenetic analyses. Blue lines indicate alternative positions of certain clades in the phylogenetic tree. A green circle (maximum support in all applicable analyses BV=100 and PP=1) or a grid containing 16 color-coded smaller squares, each reflecting the support value from one of the analyses, is depicted for each node: ultrafast bootstrap values (BV) for maximum likelihood analysis (ML); posterior probabilities (PP) for Bayesian inference (BI). Blank squares indicate an alternative topology. Analyses 1–8 were performed using all available Strepsiptera species, while analyses 9–16 were based only on *Stylops* terminals (ML analyses included *Eurystylops* as an outgroup for rooting; in BI, only *Stylops* was included, and trees were rooted automatically with BEAST2’s root sampling informed by the relaxed clock model). Analyses 1–4 and 9–12 used all 37 mitochondrial genes, while analyses 5–8 and 13–16 included only 15 genes (the protein-coding and ribosomal RNA genes), as indicated. Third codon positions of PCGs were either included (incl.) or excluded (excl.), as specified. ML analyses correspond to odd-numbered analyses, and BI analyses to even-numbered ones, as indicated. Clade I (orange) and Clade II (blue and light blue) sensu Lähteenaro et al. (2024), as well as species groups following the same reference, are indicated to the right of each species.

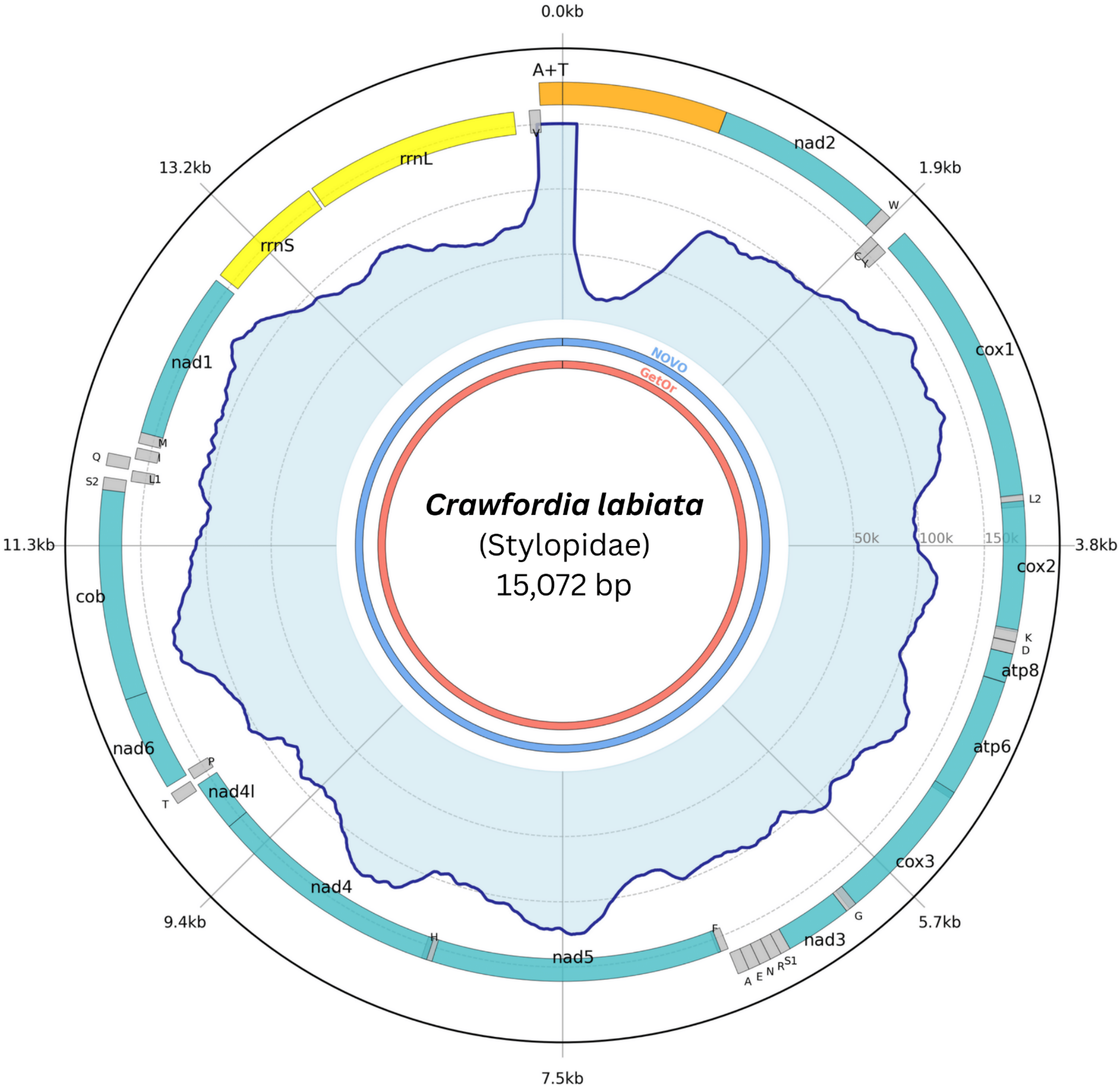


**Figure S2. Read coverage of *Crawfordia labiata* mitogenome.** Inner circles show assembled regions obtained with GetOrganelle (red) and NOVOPlasty (light blue). Read mapping coverage is in blue, with pale shading representing read coverage (thousand values abbreviated with k, e.g. 150k). Extremely high coverage in the A+T-rich region is capped to emphasize gene coverage. Gene annotation: protein-coding genes (turquoise), tRNAs (grey), rRNAs (yellow), and A+T-rich region (orange). Genes on the majority strand are placed on the outer circle and those on the minority strand on the inner circle of the mitogenome representation.

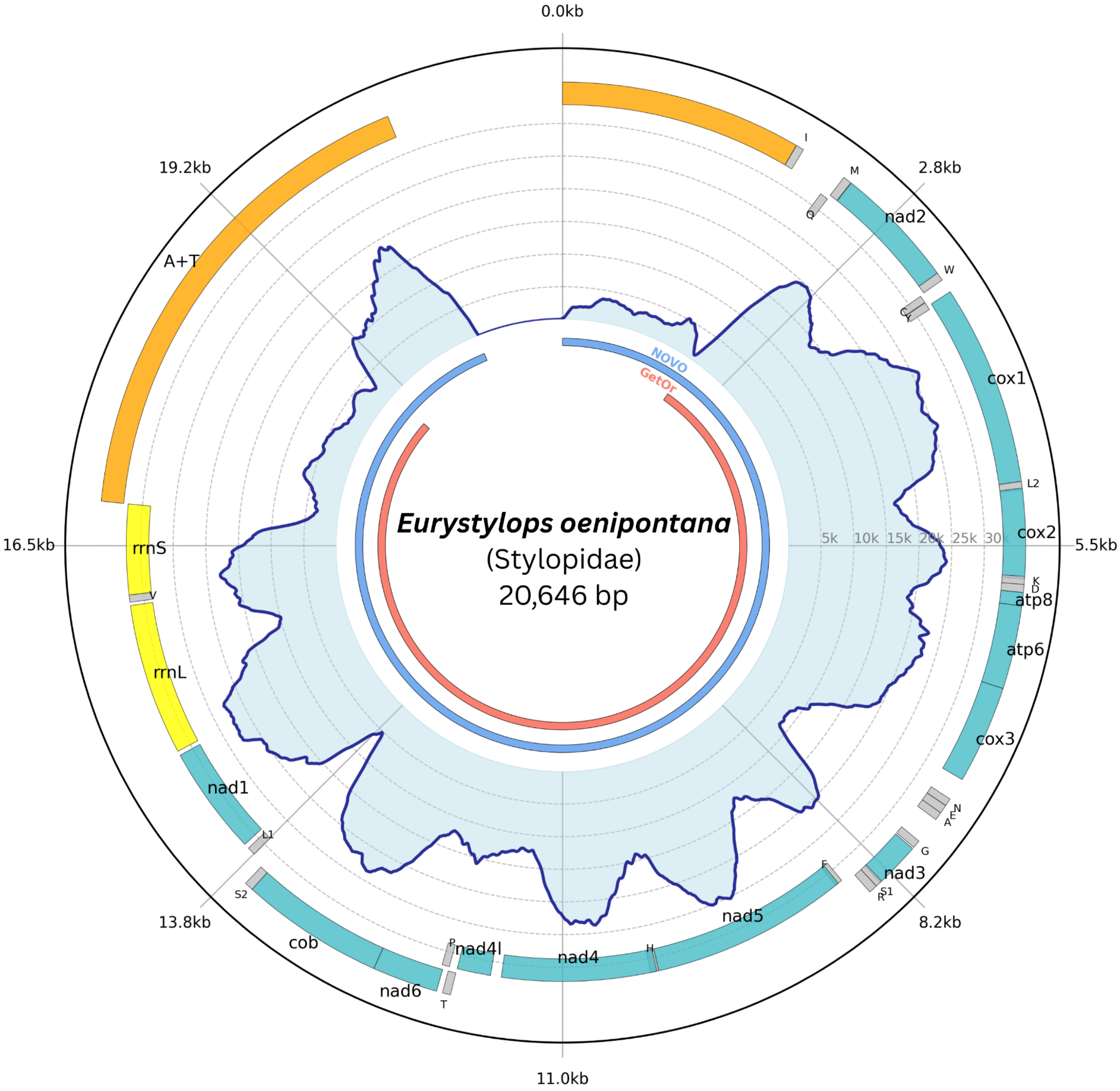


**Figure S3. Read coverage of *Eurystylops oenipontana* mitogenome.** Inner circles show assembled regions obtained with GetOrganelle (red) and NOVOPlasty (light blue). Read mapping coverage is in blue, with pale shading representing read coverage (thousand values abbreviated with k, e.g. 30k). Gene annotation: protein-coding genes (turquoise), tRNAs (grey), rRNAs (yellow), and A+T-rich region (orange). Genes on the majority strand are placed on the outer circle and those on the minority strand on the inner circle of the mitogenome representation.

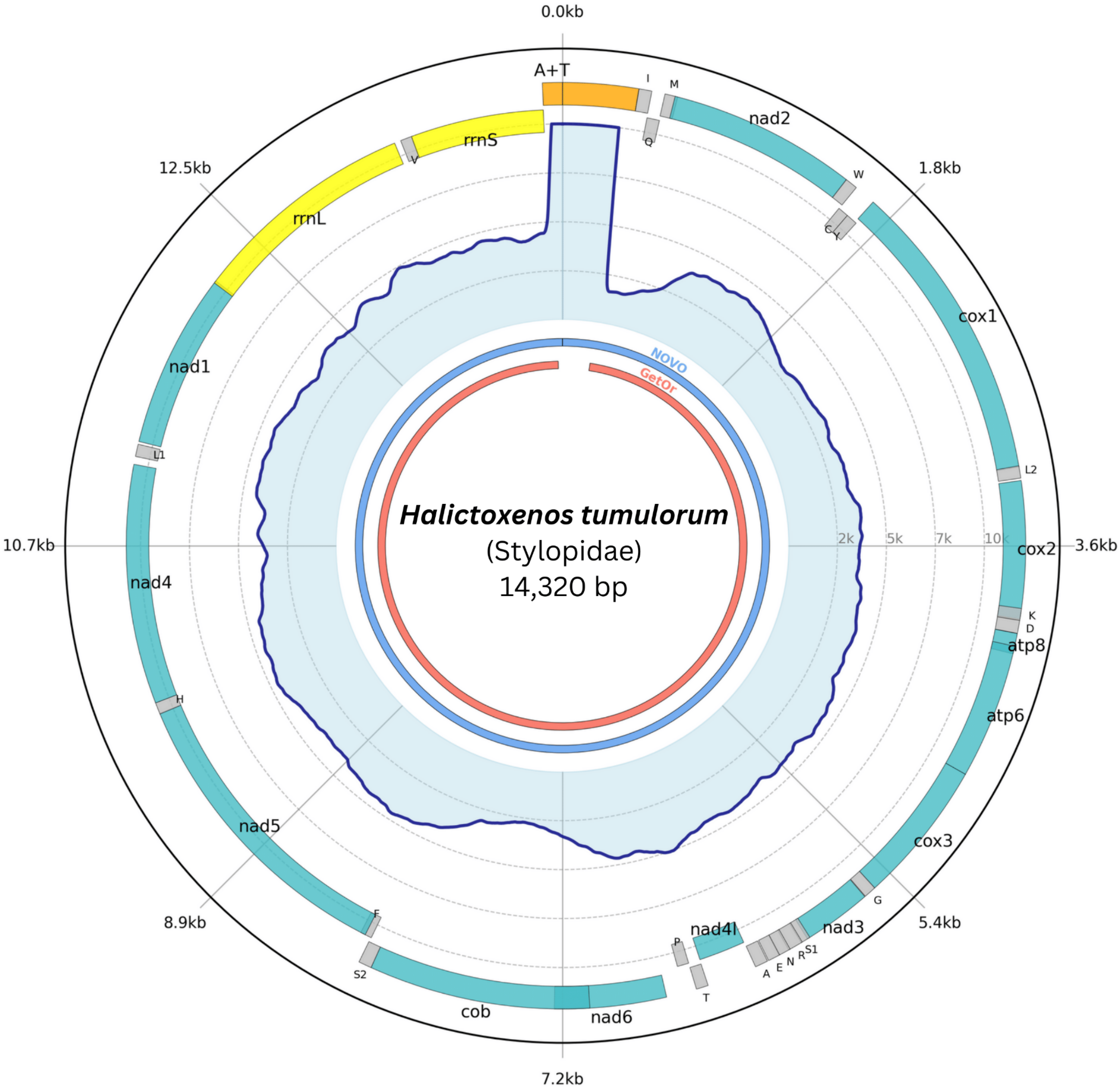


**Figure S4. Read coverage of *Halictoxenos tumulorum* mitogenome.** Inner circles show assembled regions obtained with GetOrganelle (red) and NOVOPlasty (light blue). Read mapping coverage is in blue, with pale shading representing read coverage (thousand values abbreviated with k, e.g. 10k). Extremely high coverage in the A+T-rich region is capped to emphasize gene coverage. Gene annotation: protein-coding genes (turquoise), tRNAs (grey), rRNAs (yellow), and A+T-rich region (orange). Genes on the majority strand are placed on the outer circle and those on the minority strand on the inner circle of the mitogenome representation.

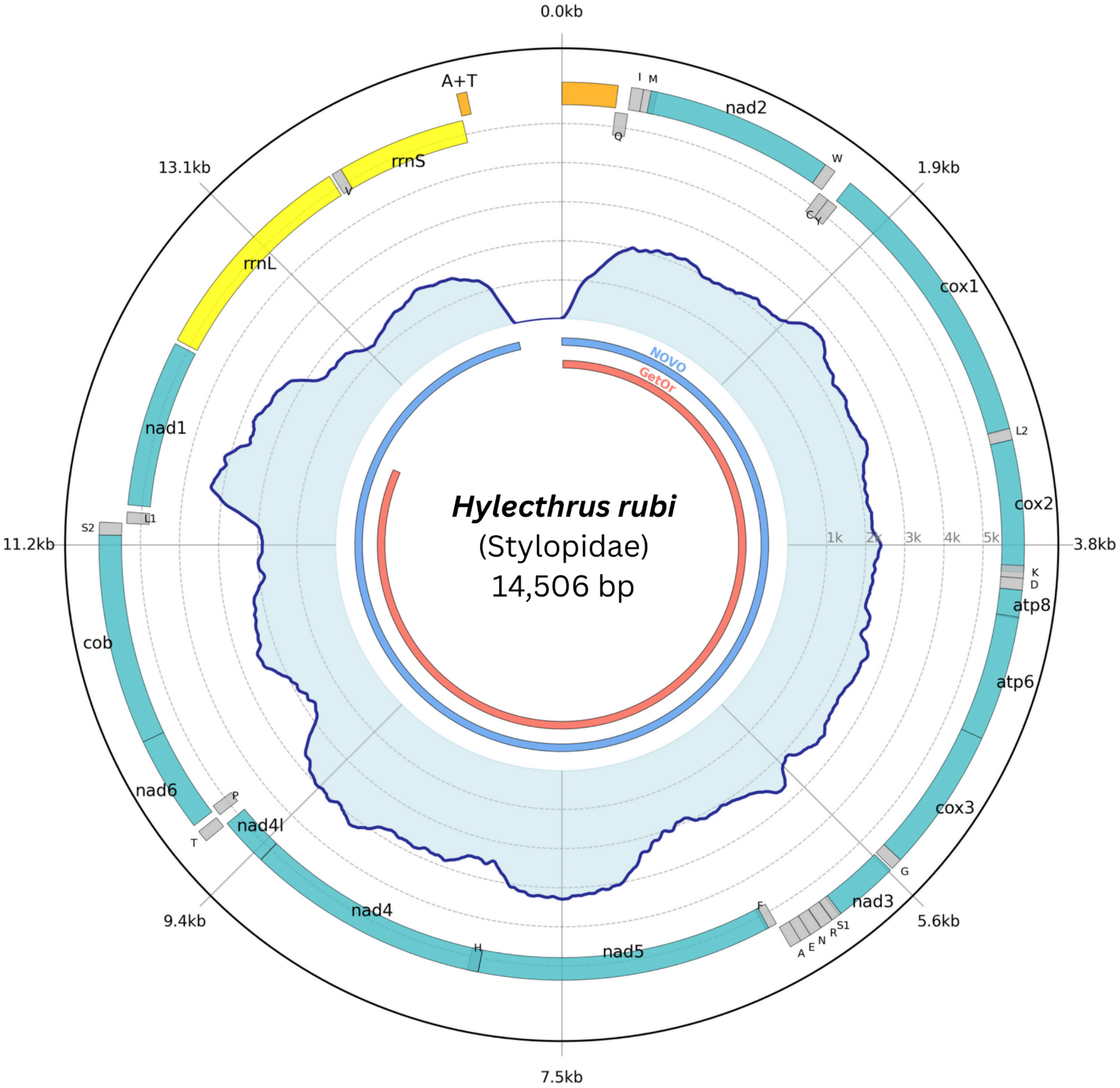


**Figure S5. Read coverage of *Hylecthrus rubi* mitogenome.** Inner circles show assembled regions obtained with GetOrganelle (red) and NOVOPlasty (light blue). Read mapping coverage is in blue, with pale shading representing read coverage (thousand values abbreviated with k, e.g. 50k). Gene annotation: protein-coding genes (turquoise), tRNAs (grey), rRNAs (yellow), and A+T-rich region (orange). Genes on the majority strand are placed on the outer circle and those on the minority strand on the inner circle of the mitogenome representation.

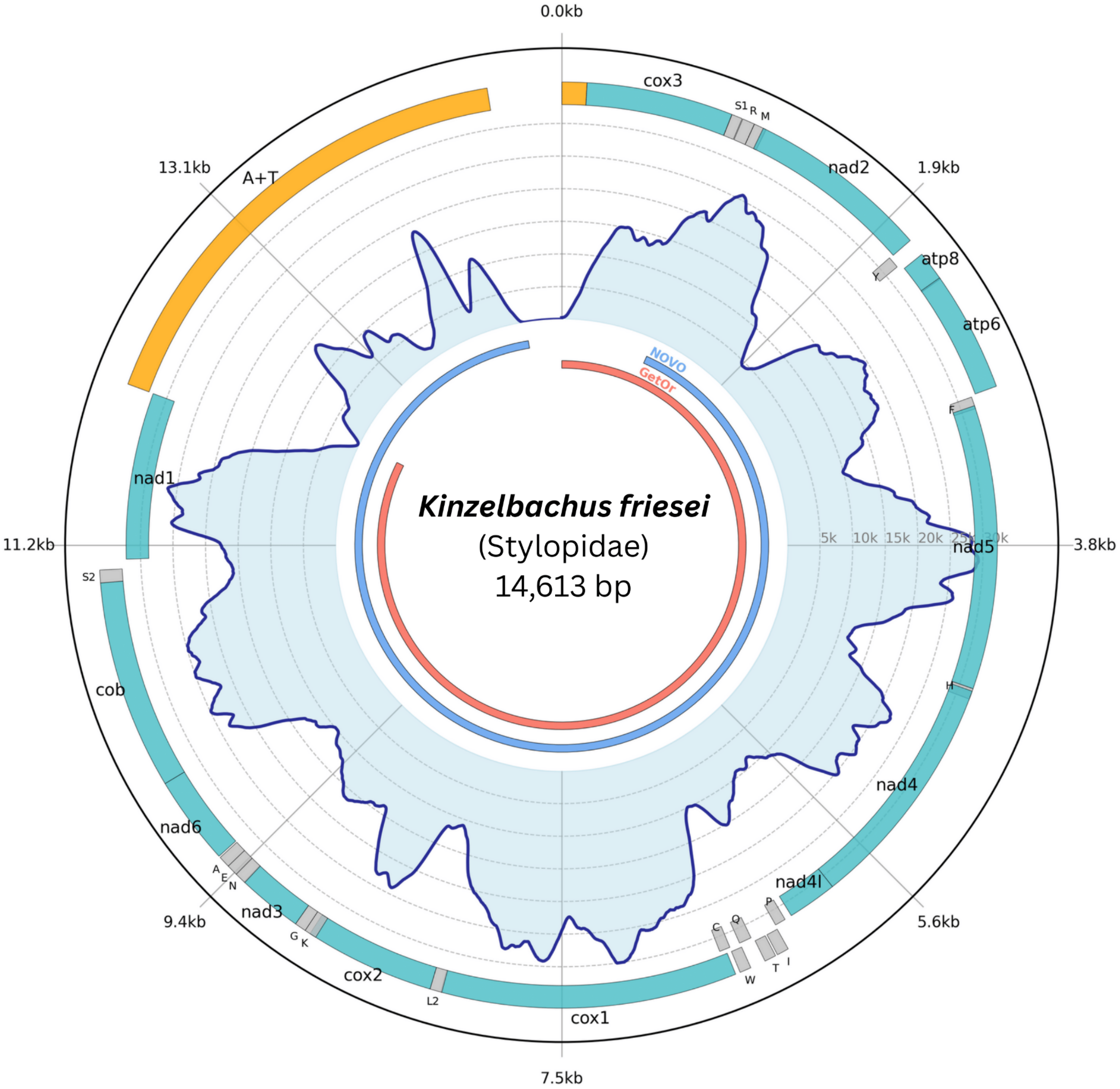


**Figure S6. Read coverage of *Kinzelbachus friesei* mitogenome.** Inner circles show assembled regions obtained with GetOrganelle (red) and NOVOPlasty (light blue). Read mapping coverage is in blue, with pale shading representing read coverage (thousand values abbreviated with k, e.g. 50k). Gene annotation: protein-coding genes (turquoise), tRNAs (grey), rRNAs (yellow), and A+T-rich region (orange). Genes on the majority strand are placed on the outer circle and those on the minority strand on the inner circle of the mitogenome representation.

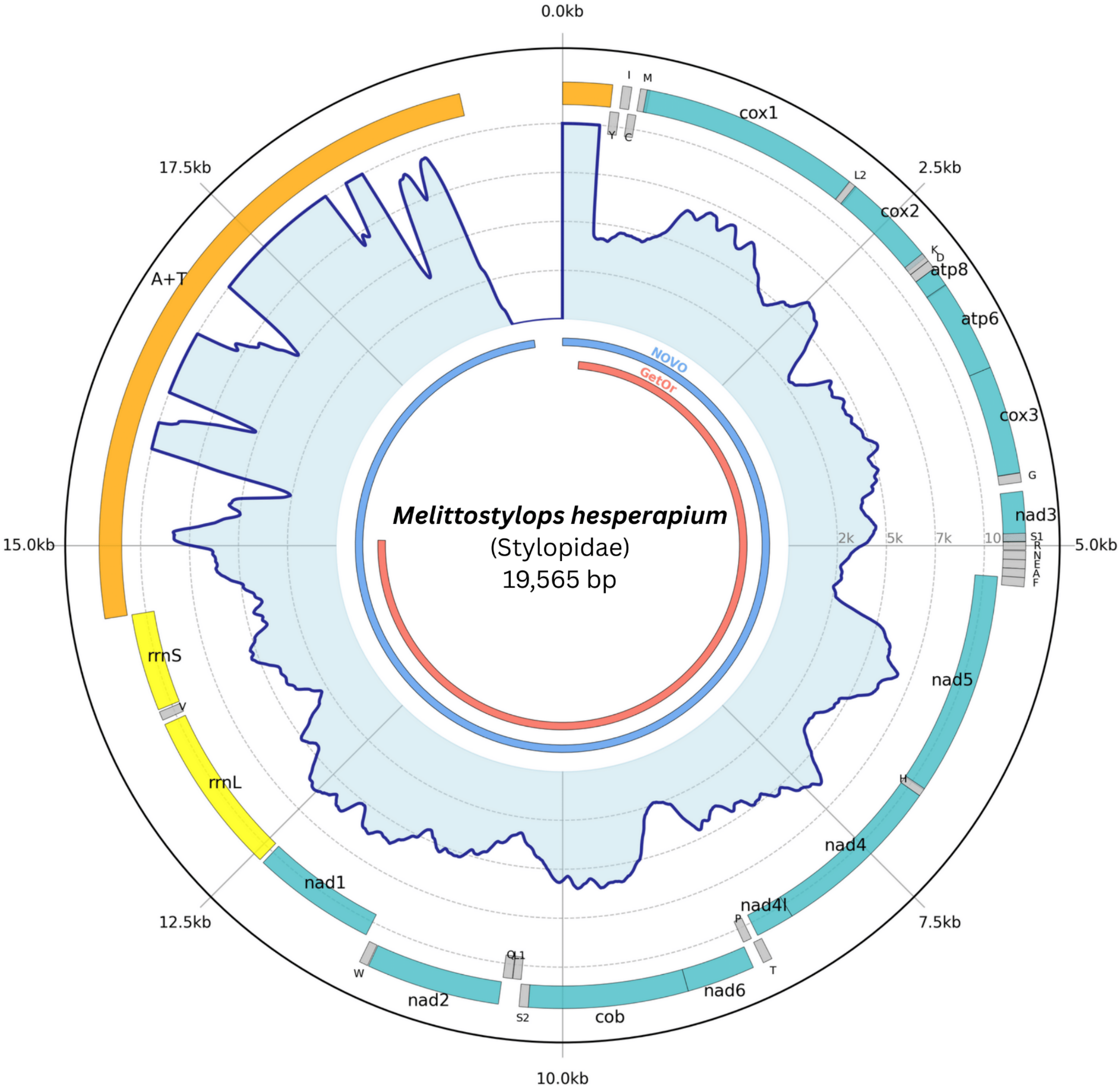


**Figure S7. Read coverage of *Melittostylops hesperapium* mitogenome.** Inner circles show assembled regions obtained with GetOrganelle (red) and NOVOPlasty (light blue). Read mapping coverage is in blue, with pale shading representing read coverage (thousand values abbreviated with k, e.g. 10k). Extremely high coverage in the A+T-rich region is capped to emphasize gene coverage. Gene annotation: protein-coding genes (turquoise), tRNAs (grey), rRNAs (yellow), and A+T-rich region (orange). Genes on the majority strand are placed on the outer circle and those on the minority strand on the inner circle of the mitogenome representation.

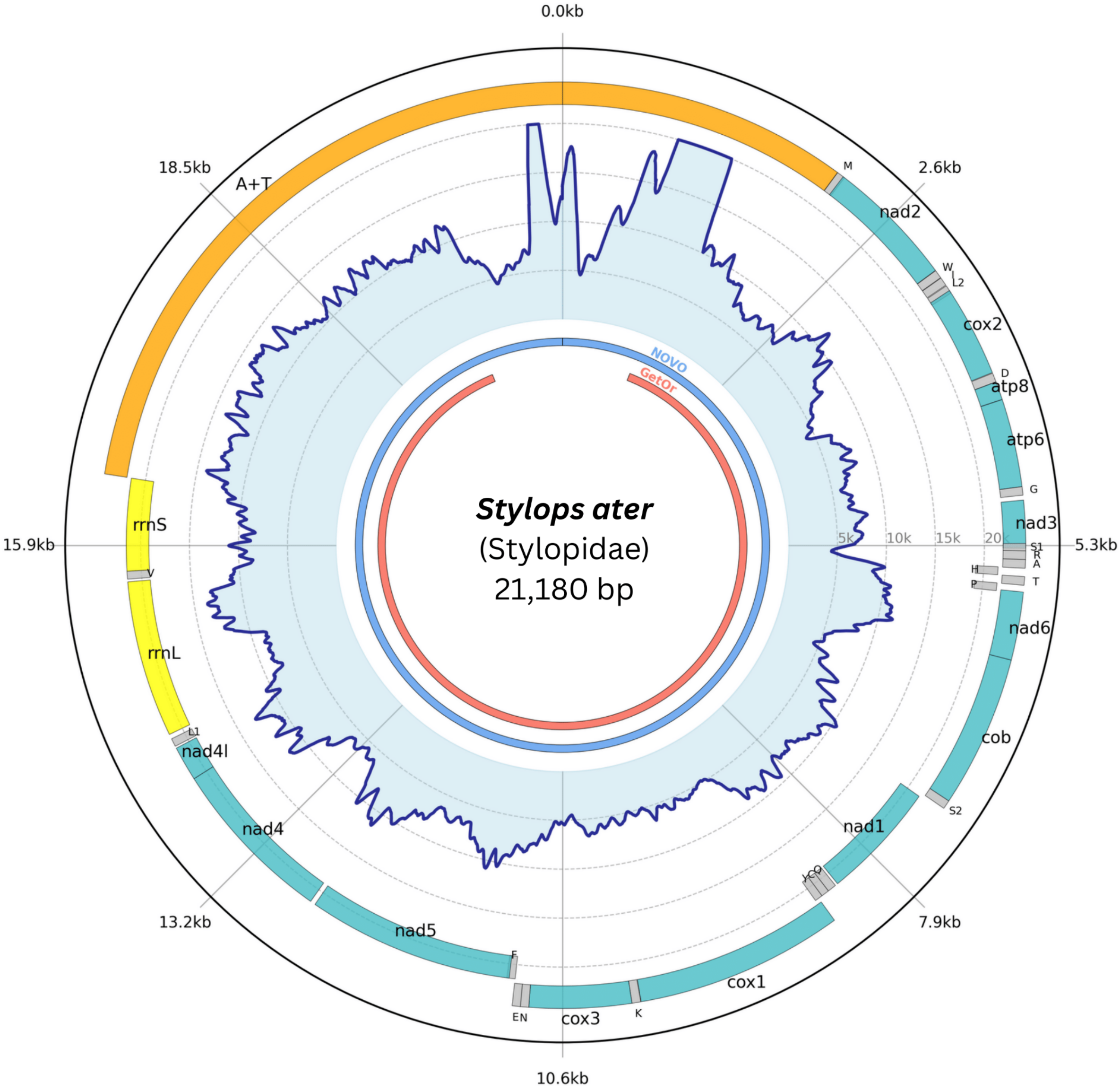


**Figure S8. Read coverage of *Stylops ater* mitogenome.** Inner circles show assembled regions obtained with GetOrganelle (red) and NOVOPlasty (light blue). Read mapping coverage is in blue, with pale shading representing read coverage (thousand values abbreviated with k, e.g. 20k). Extremely high coverage in the A+T-rich region is capped at 20k to emphasize gene coverage. Gene annotation: protein-coding genes (turquoise), tRNAs (grey), rRNAs (yellow), and A+T-rich region (orange). Genes on the majority strand are placed on the outer circle and those on the minority strand on the inner circle of the mitogenome representation.

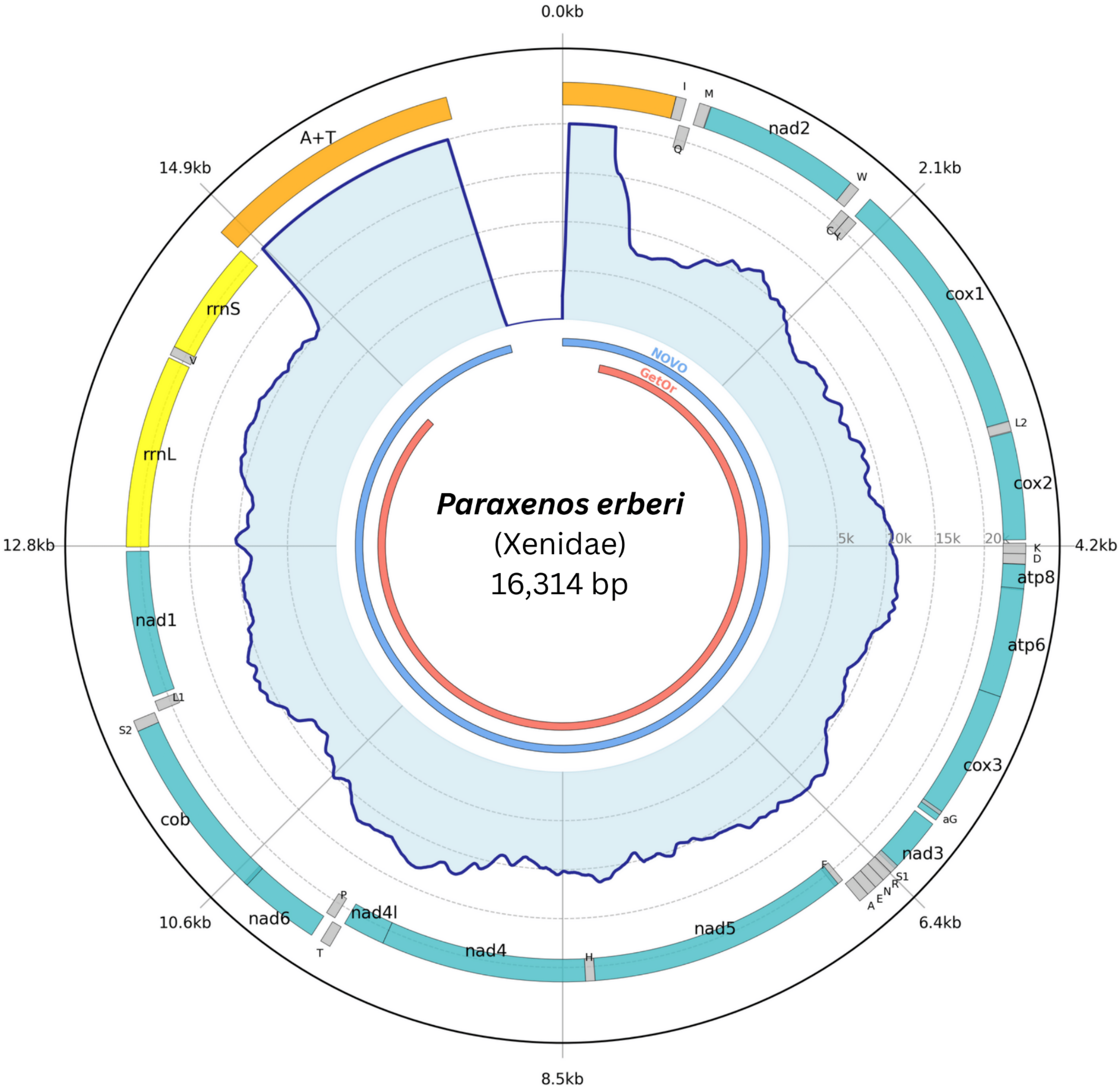


**Figure S9. Read coverage of *Paraxenos erberi* mitogenome.** Inner circles show assembled regions obtained with GetOrganelle (red) and NOVOPlasty (light blue). Read mapping coverage is in blue, with pale shading representing read coverage (thousand values abbreviated with k, e.g. 20k). Extremely high coverage in the A+T-rich region is capped at 20k to emphasize gene coverage. Gene annotation: protein-coding genes (turquoise), tRNAs (grey), rRNAs (yellow), and A+T-rich region (orange). Genes on the majority strand are placed on the outer circle and those on the minority strand on the inner circle of the mitogenome representation.

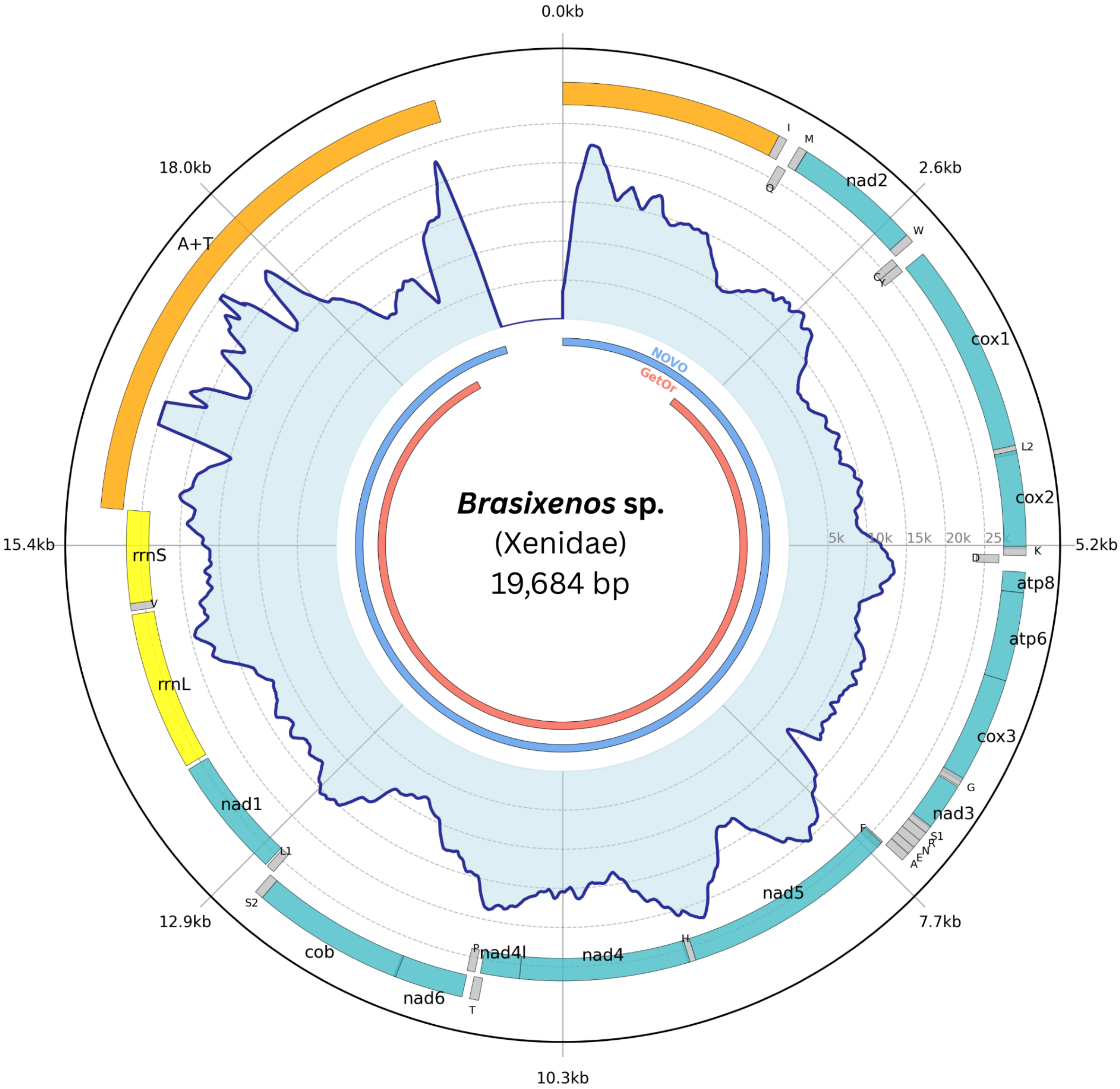


**Figure S10. Read coverage of *Brasixenos sp.* mitogenome.** Inner circles show assembled regions obtained with GetOrganelle (red) and NOVOPlasty (light blue). Read mapping coverage is in blue, with pale shading representing read coverage (thousand values abbreviated with k, e.g. 25k). Extremely high coverage in the A+T-rich region is capped at 25k to emphasize gene coverage. Gene annotation: protein-coding genes (turquoise), tRNAs (grey), rRNAs (yellow), and A+T-rich region (orange). Genes on the majority strand are placed on the outer circle and those on the minority strand on the inner circle of the mitogenome representation.

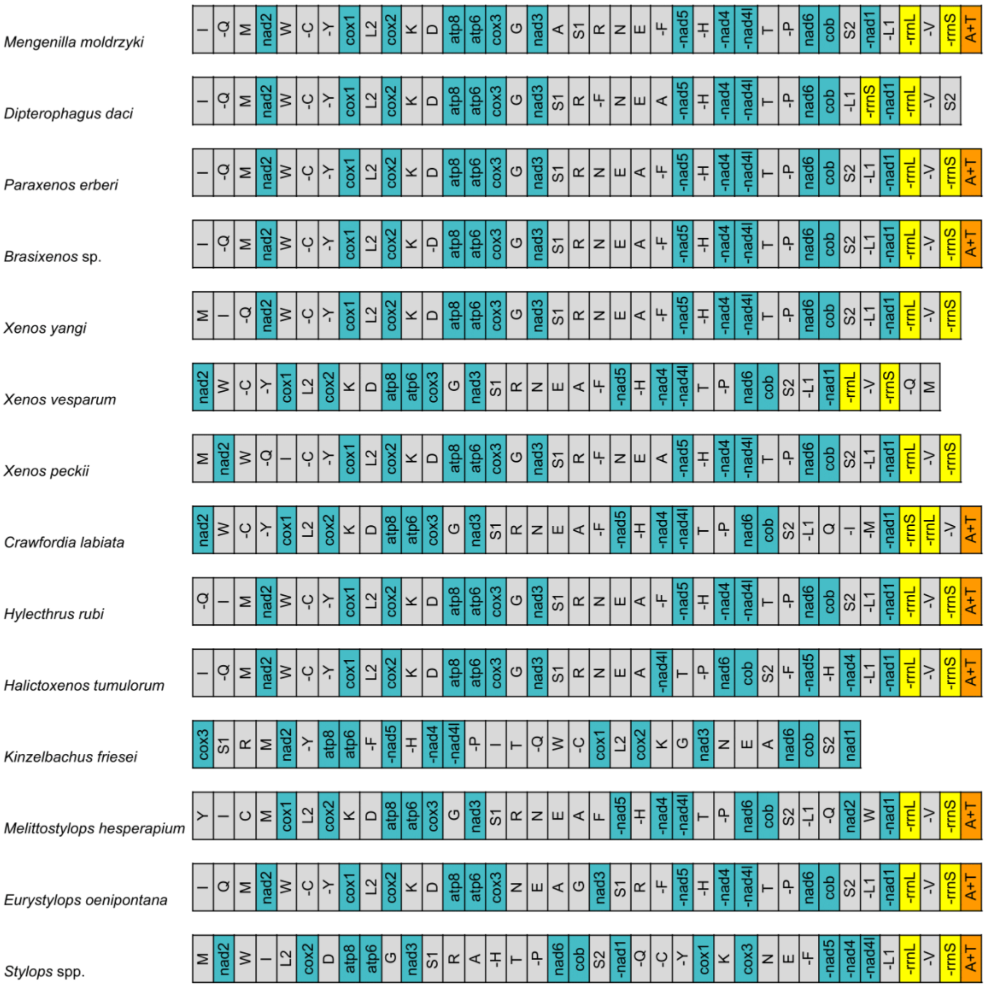


**Figure S11.** Mitochondrial gene orders of Strepsiptera obtained from annotations. Gene lengths are not drawn to scale. Genes in the majority strand are not marked while genes in the minority strand marked explicitly with a minus (-). Colour coding: protein-coding genes (PCGs; blue), transfer RNAs (tRNAs; grey), ribosomal RNAs (rRNAs; yellow), A+T-rich region (A+T; orange).

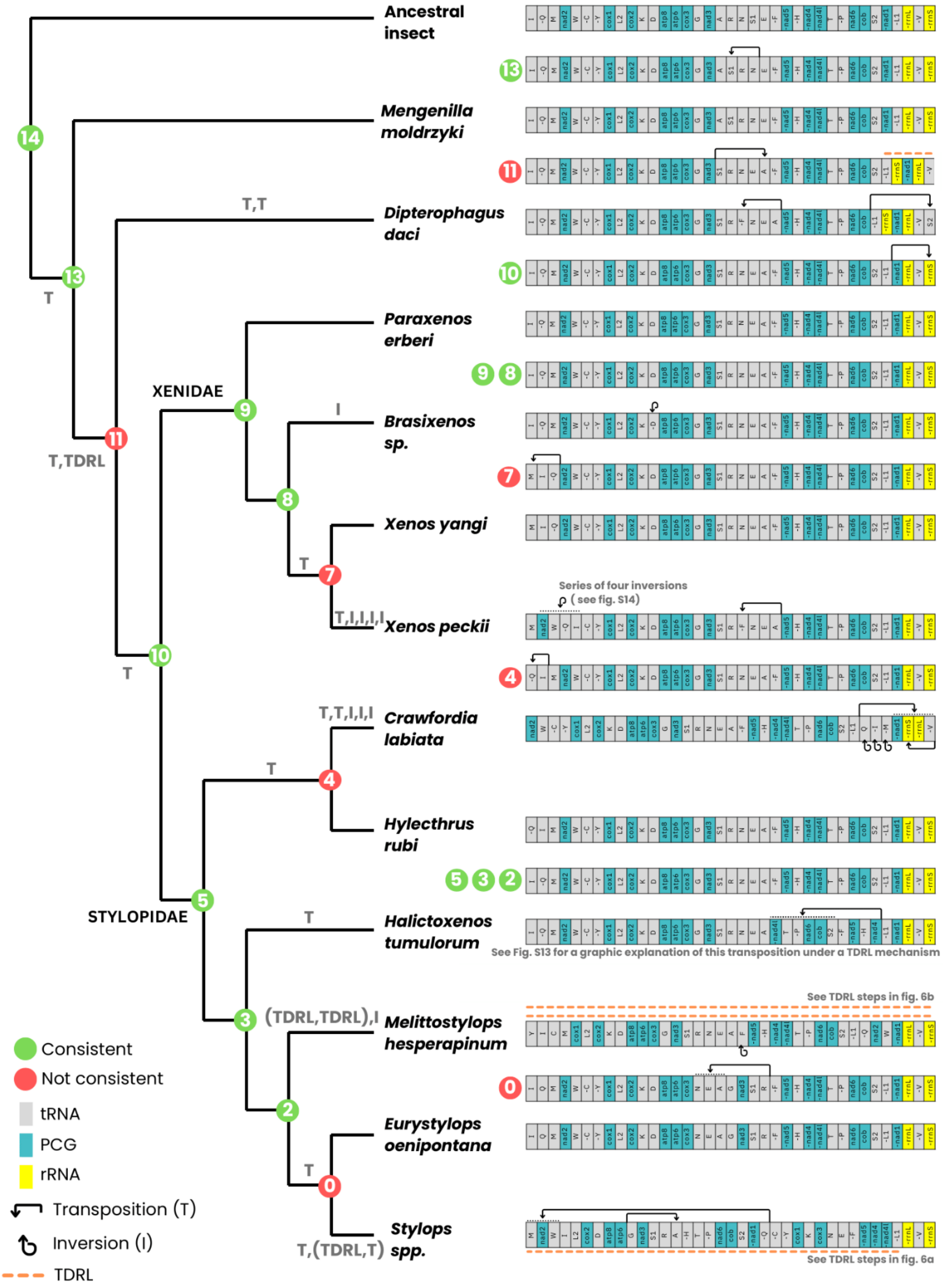


**Figure S12.** Gene rearrangement reconstruction in the phylogenetic tree of Strepsiptera. Nodes are colour-coded to reflect TreeREx consistency (green: consistent, red: inconsistent) and numbered for reference as in Figure 4. Gene orders for terminal taxa (by species/genus names) and ancestral putative gene orders (by node numbers) are illustrated to the right. Gene orders display protein-coding genes (PCGs; blue), tRNAs (grey), and rRNAs (yellow), with genes in the minority strand marked with minus (-). Rearrangement events: transpositions (T; arrows indicate original (tail) and new (head) positions of relocated genes, multi-gene sets marked by black dotted lines), inversions (I; spiral arrows), and Tandem Duplication Random Loss (TDRL; orange dashed lines). Rearrangement abbreviations are mapped onto branches according to recommended TreeREx analysis (in the following order: strong consistency, weak consistency, and parsimonious weak consistency).

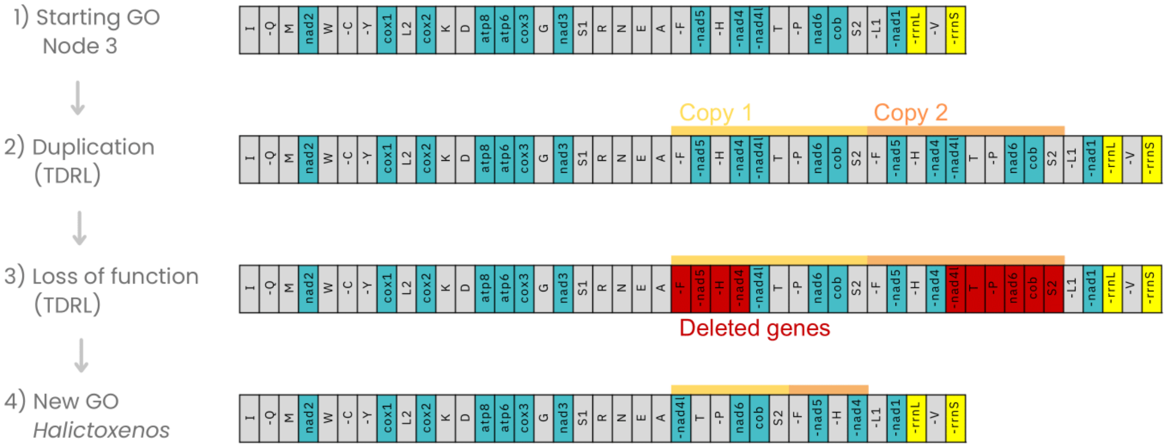


**Figure S13.** Sequential steps illustrating gene rearrangements in *Halictoxenos*. Gene rearrangements from the ancestral node 3 to *Halictoxenos*, involving a transposition event explained by the TDRL mechanism. Yellow bars indicate the genes from the “copy 1”; orange bars represent genes from the “copy 2” generated by TDRL. Gene types are represented by colored rectangles: tRNAs (grey), PCGs (blue), rRNAs (yellow) and genes that lost their function and later lost (red). Genes in the minority strand with a minus symbol (-).

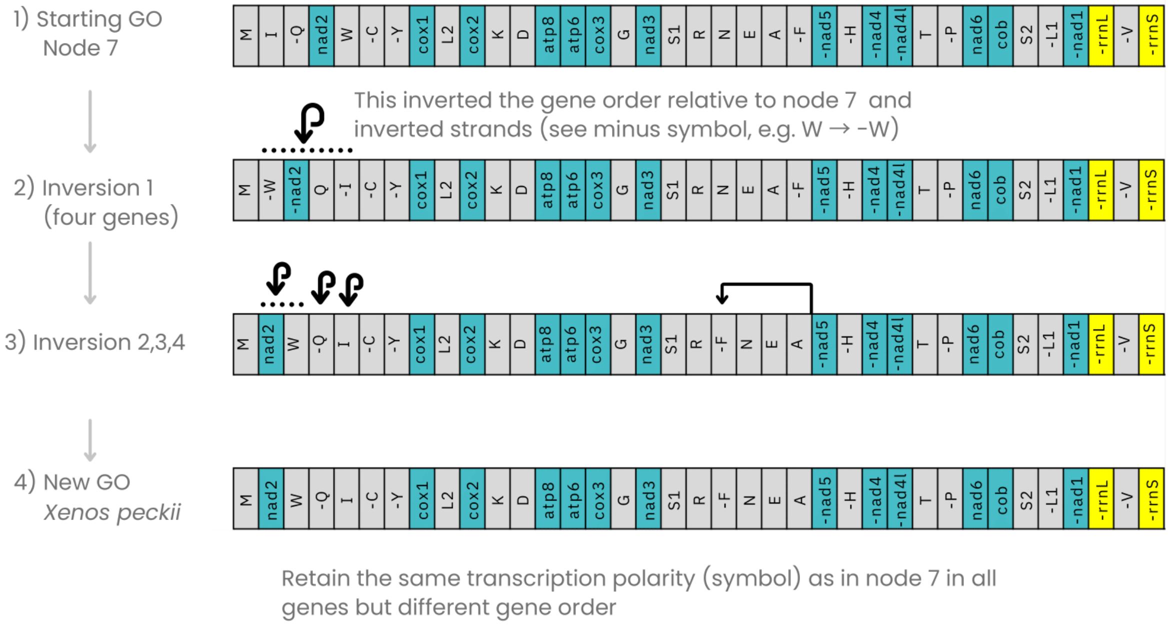


**Figure S14. Mitogenome gene rearrangements in *Xenos peckii*.** Graphic representation of the series of four gene inversions inferred by TreeREx (for the revised interpretation see fig. 5). Spiral arrows indicate each inferred inversion event, multi-gene sets affected by a rearrangement are marked by black dotted lines. Square arrow indicates original (tail) and new (head) position of relocated gene. Gene orders display protein-coding genes (PCGs; blue), tRNAs (grey), and rRNAs (yellow), with minority strand orientation marked with minus (-).

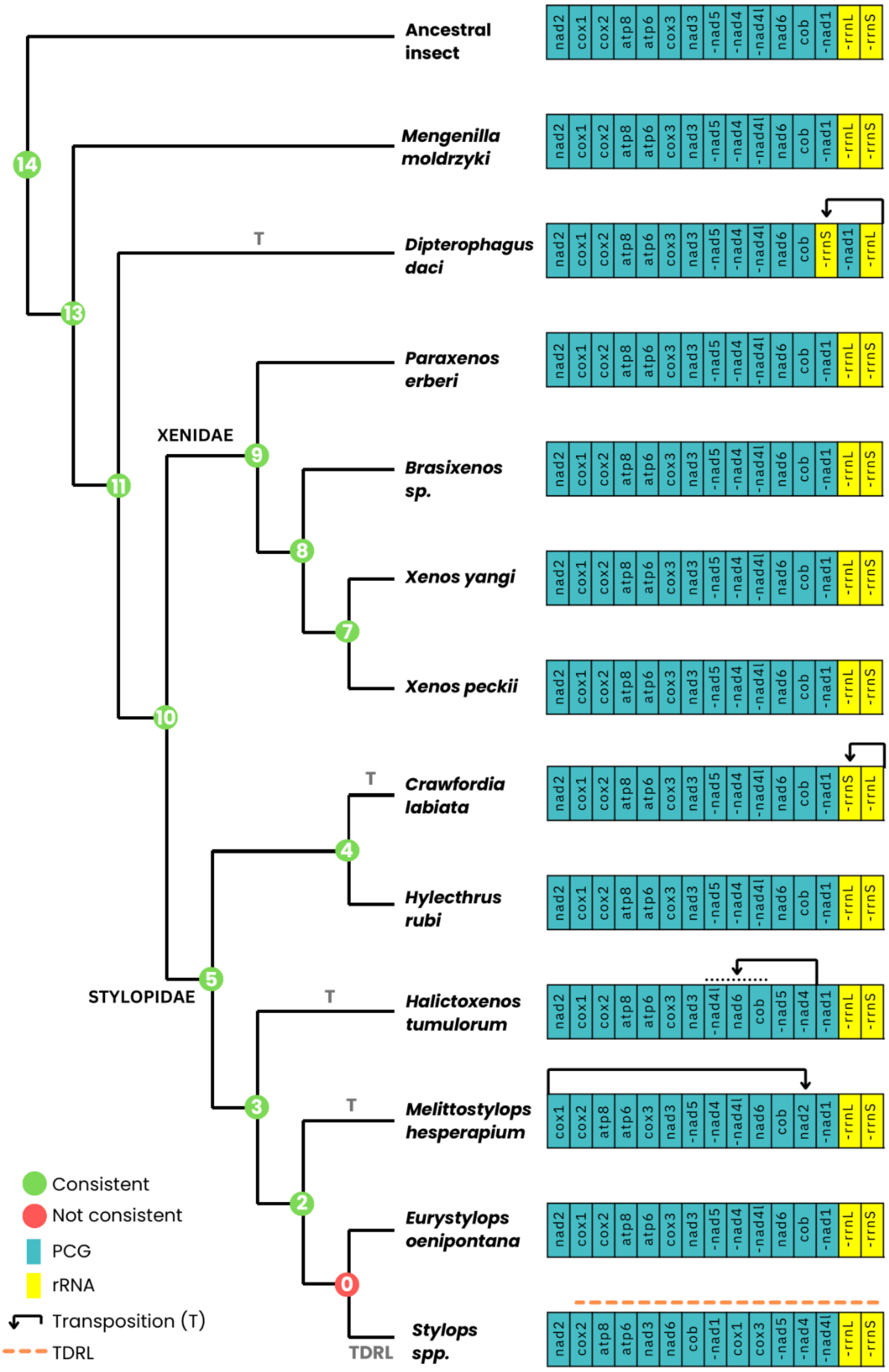


**Figure S15**. Gene rearrangement reconstruction of protein-coding genes and ribosomal RNA genes, disregarding the tRNAs, in the phylogenetic tree of Strepsiptera. Nodes are colour-coded to reflect TreeREx consistency (green: consistent, red: inconsistent) and numbered for reference as in Figure 5. Gene orders for terminal taxa (by species/genus) are illustrated to the right. Gene orders display protein-coding genes (PCGs; blue), and rRNAs (yellow), with genes in the minority strand marked with minus (-). Rearrangement events: transpositions (T; arrows indicate original (tail) and new (head) positions of relocated genes, multi-gene sets marked by black dotted lines), and Tandem Duplication Random Loss (TDRL; orange dashed lines). Rearrangement abbreviations are mapped onto branches according to recommended TreeREx analysis (in the following order: strong consistency, weak consistency, and parsimonious weak consistency).

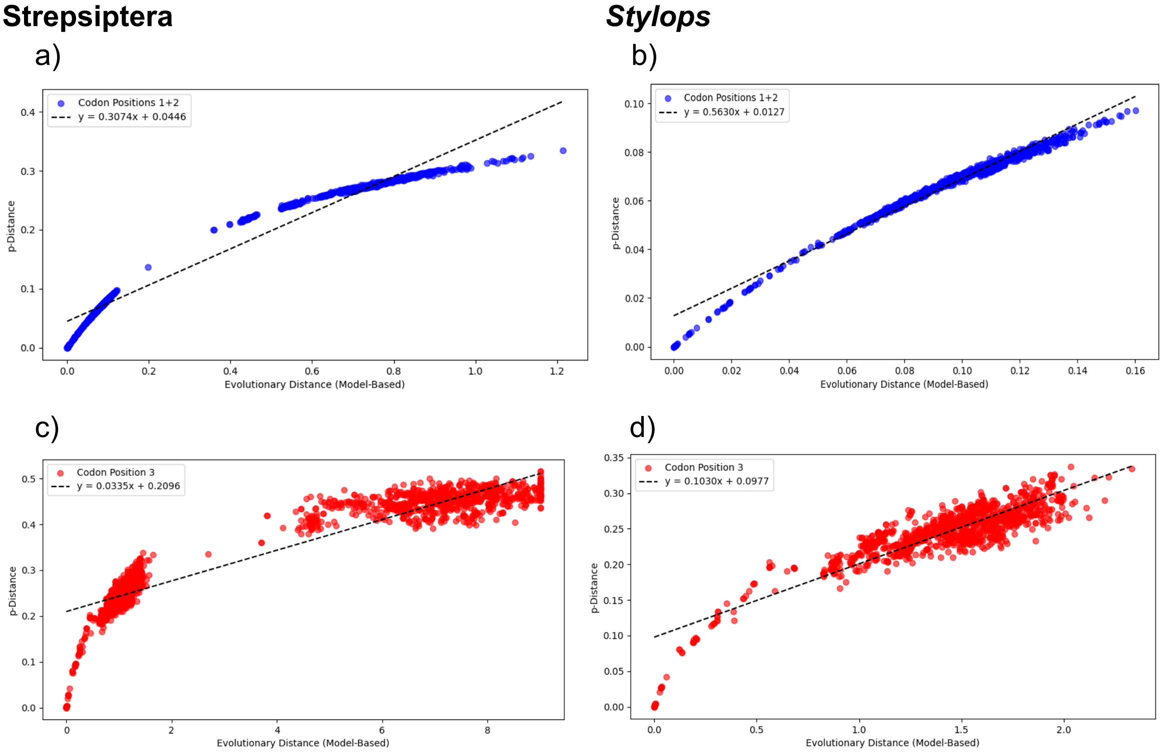



**Figure S16.** Saturation plots of uncorrected p-distance versus model-based evolutionary distance (GTR+F+I+G4). Strepsiptera dataset: Left panels show first and second codon positions (a, blue) and third codon position (c, red). *Stylops* dataset: Right panels show first and second codon positions (b, blue) and third codon position (d, red).

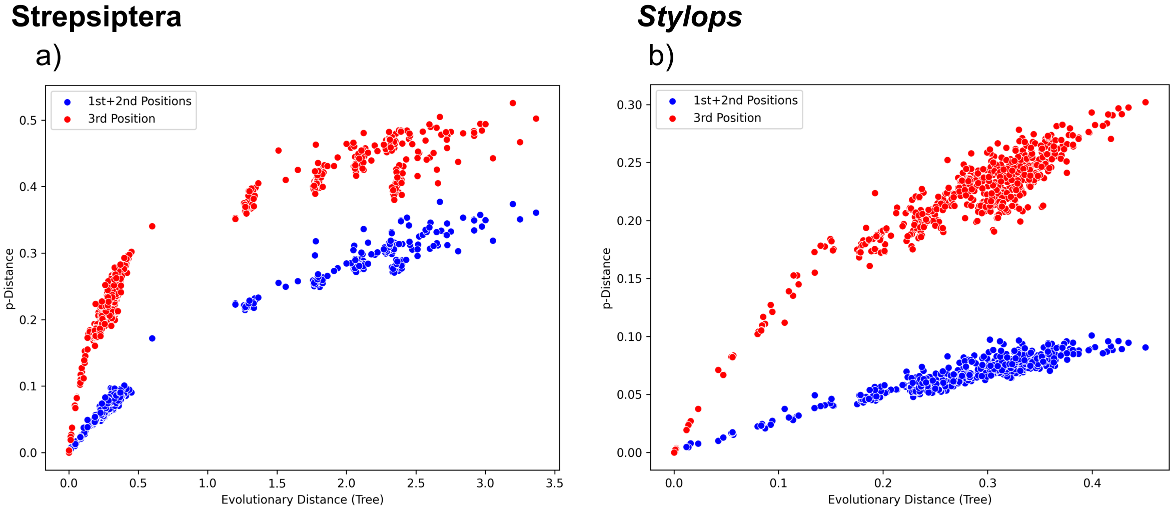



**Figure S17.** Saturation plots of uncorrected p-distance versus evolutionary distance (from phylogenetic analysis # 1) following Klopfstein et al. (2013). First and second codon positions are shown in blue, and third codon positions in red. (a) Strepsiptera dataset; (b) *Stylops* dataset.
